# De novo designed protein binders for programmable control of biomolecular condensates

**DOI:** 10.64898/2026.12.18.775121

**Authors:** Duc-Duy Vu, Sadek Amhaz, Enrico Lavagna, Enzo Rakotomalala-lo, Vinod Aera, Marie-Aude Plamont, Alessandro Barducci, Zoher Gueroui, Massimiliano Bonomi

## Abstract

Controlling the molecular interactions that drive biomolecular condensation offers opportunities to manipulate cellular organization. Here, we demonstrate how *de novo* designed protein binders can regulate the assembly and composition of synthetic biomolecular condensates in mammalian cells. Using AI-guided protein design and *in silico* affinity maturation, we generated binders targeting the interaction module of the phase-separating scaffold and experimentally screened 60 candidates. Designed binders were recruited to condensates and suppressed their formation in a concentration- and affinity-dependent manner. Single-cell analysis revealed a transition from client-like recruitment at low binder concentrations to inhibition of condensate formation at higher concentrations. Ultra coarse-grained simulations showed how binders enrich within condensates and disrupt the multivalent network by competing for scaffold interaction sites. Furthermore, coupling designed binders to an RNA-binding domain enabled selective RNA recruitment to condensates. Our work establishes genetically encodable molecular regulators for programming condensate assembly and composition without redesigning the underlying scaffold.

## INTRODUCTION

Biomolecular condensates have emerged as important organizers of cellular biochemistry, concentrating selected molecules into dynamic, membrane-less compartments (1, 2). Inspired by these endogenous assemblies, synthetic biomolecular condensates have attracted growing interest as platforms for investigating the principles of cellular organization and engineering new cellular functions (3). By recapitulating the molecular principles underlying endogenous condensates, synthetic systems can be programmed to form artificial organelle-like compartments that spatially organize biochemical reactions while maintaining a dynamic exchange with the surrounding cytoplasm (4, 5). Such systems have been used to concentrate enzymes, organize signaling pathways, regulate post-translational modifications, control metabolic flux, deliver biomolecules and organelles (6, 7). The combination of molecular reversibility and spatial organization makes synthetic condensates attractive platforms for biotechnology and therapeutic applications (3).

Despite these advances, a major challenge remains the development of molecular tools to control condensate assembly and dynamics in a programmable and modular manner. Existing strategies have demonstrated that synthetic condensates can be regulated by tuning scaffold expression levels, multivalency, interaction motifs, environmentally responsive elements, chemically induced dimerization systems, optogenetic modules, or external environmental cues (8–14). While highly effective, many of these strategies require modifications to the phase-separating scaffold, either by introducing engineered regulatory domains or by redesigning its interaction network. As a result, adapting these approaches to different condensate systems may require additional scaffold engineering, limiting their modularity and transferability (3).

An attractive alternative would be to regulate condensates through genetically encodable protein binders that target the molecular interactions driving phase separation without altering the scaffold itself (15). In this framework, binders recognizing interaction modules within the scaffold could compete with scaffold-scaffold interactions, thus modulating condensate formation in an affinity- and concentration-dependent manner. Such an approach would establish a modular strategy analogous to competitive inhibition, in which condensates could be controlled by independently encoded molecular regulators rather than by redesigning the underlying phase-separating scaffold.

Until recently, this concept was difficult to implement, as the generation of proteins capable of specifically recognizing target protein interfaces remained a major challenge, often requiring the experimental screening of thousands of candidates to identify functional binders. Recent advances in deep-learning protein structure prediction, exemplified by AlphaFold and related methods, have transformed our ability to predict protein structures from amino acid sequence alone (16–18). Combined with emerging AI-guided protein-design approaches based on diffusion models, hallucination, and protein language models, it is now possible to design binders with high structural accuracy, affinity, and specificity against user-defined targets, with increasingly high experimental success rates (19–22).

Here, we leverage these advances to establish a *de novo* protein-design strategy for the programmable regulation of synthetic biomolecular condensates. We focus on the synthetic multivalent scaffold 5Fm, which undergoes concentration-dependent phase separation in mammalian cells (23–25). Rather than redesigning the scaffold, we computationally designed protein binders targeting the Fm interaction module to interfere with the intermolecular interactions driving condensate assembly. Candidate binders were generated using two complementary protein-design approaches, screened experimentally *in vitro*, and affinity-matured to obtain binders spanning a range of binding affinities. Moreover, we demonstrated that these designed binders are recruited to synthetic condensates at low concentration and inhibit their formation at higher concentration in living cells, with the extent of inhibition depending on binder affinity. Ultra coarse-grained simulations provided a mechanistic basis for this behavior, revealing how binders disrupt the multivalent interaction network sustaining phase separation.

Finally, we explored whether designed binders could serve as modular tools for functionalizing synthetic condensates by coupling condensate targeting to additional molecular activities. By fusing the binders to RNA-binding proteins, we demonstrated the specific recruitment of target mRNAs into synthetic condensates, illustrating how designed binders can not only regulate condensate assembly but also extend their functional capabilities. Together, our work establishes *de novo*-designed protein binders as genetically encodable tools for regulating and functionalizing synthetic biomolecular condensates, providing a modular strategy to control condensate assembly and composition without redesigning their underlying scaffolds.

## RESULTS

### *De novo* design of Fm protein binders

To construct fully encodable and programmable condensates, we build upon our synthetic 5Fm condensate system (**Fig. 1a**), which has been characterized in previous studies (23–25). The 5Fm construct is a pentameric tandem repeat of FKBP12 carrying the F36M mutation (Fm). Each Fm unit homodimerizes with another at micromolar concentrations (26), and linking five Fm modules provides the multivalent contacts that drive concentration-dependent and reversible phase separation (**Fig. 1b**). The addition of the small molecule FK506 has been shown to dissolve the condensates by binding at the Fm dimerization interface (24, 26). Here, we designed proteins that bind the same interface, thereby competing with Fm-Fm interactions and ultimately dissolving the condensates through a genetically encodable and tunable modulator (**Fig. 1b**).

**Figure 1.**
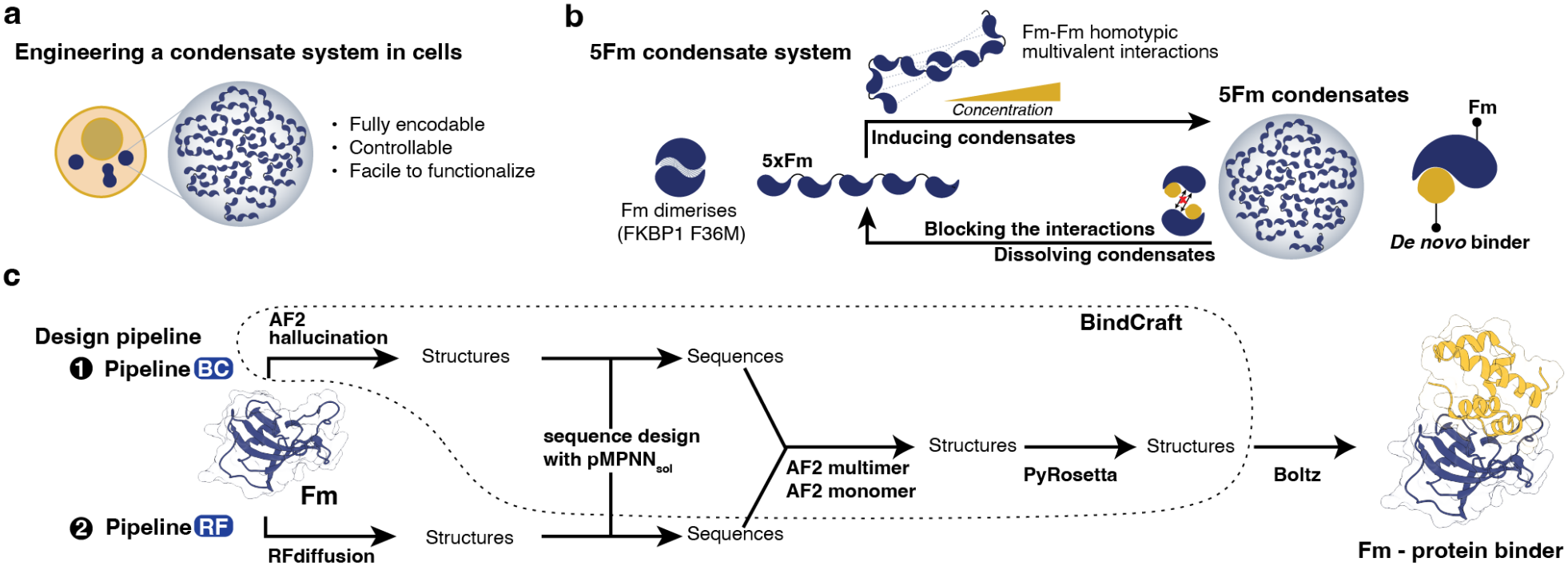
*De novo* design of protein binders for controlling 5Fm condensates in cells. (**a**) Engineering a condensate system in cells. (**b**) The 5Fm condensates are based on FKBP12 F36M (Fm) proteins that can dimerize at micromolar concentrations. Fm is concatenated to form a pentamer that generates multivalent interactions and can be induced to form condensates upon increasing concentrations. *De novo* binders are designed to bind to the Fm dimerized interface, thus blocking the interactions and dissolving the condensates. (**c**) Design pipelines for designing protein binders.

We used two complementary AI-guided protein design approaches (**Fig. 1c**): one based on BindCraft (pipeline BC) (19) and one based on RFdiffusion and proteinMPNN (pipeline RF) (20, 21). Both pipelines have been experimentally validated and typically reach double-digit success rates in designing protein binders (19, 20), although they generate binders in fundamentally different ways. BindCraft uses AlphaFold hallucination to generate backbone and amino acid sequence in a single step (27). RFdiffusion instead proceeds in two stages: backbones are generated by diffusion (20), and sequences are subsequently designed with proteinMPNN (21). A further distinguishing feature of BindCraft is its extensive filtering stage, which tests the self-consistency of structures predicted by AlphaFold 2-multimer and monomer (16, 28) and filters designs based on biophysical properties calculated with PyRosetta (29). This filtering step likely contributes to the higher reported success rate of BindCraft compared to RFdiffusion (19). To potentially increase the hit rate, we analyzed the backbone frameworks obtained with RFdiffusion using the same filters used by BindCraft (**Fig. 1c**).

Both pipelines started from an AlphaFold 3 model of Fm (17), with hotspots fixed at residues 37 and 57, the two hydrophobic residues important for Fm dimerization. For pipeline BC, we generated a set of 100 binders composed of 50-100 residues, which passed all filters. For pipeline RF, we generated 1000 backbone trajectories with RFdiffusion and injected them into the BindCraft pipeline, so that sequences were designed with proteinMPNN using the soluble weight version (30) and filtered with AlphaFold 2-monomer, AlphaFold 2-multimer, and PyRosetta (16, 28, 29).

The structures of all binders that passed the filters from both pipelines were re-modeled with Boltz-1 (18), further filtered based on Boltz-1 confidence metrics, and ranked by the ipTM averaged over AlphaFold 2 and Boltz-1. In total, 85 designs from pipeline BC and 131 designs from pipeline RF passed the Boltz-1 filtering stage. Overall, the confidence scores were high, and binders from pipeline RF scored marginally better than those from pipeline BC across ipTM, ipAE (AF2), and ipDE (Boltz-1) (**Fig. 2a, S1**). Ultimately, we selected the top 10 designs from each pipeline, named RF10-19 and BC10-19, respectively, for binding validation by biolayer interferometry (**Fig. 2a**).

**Figure 2.**
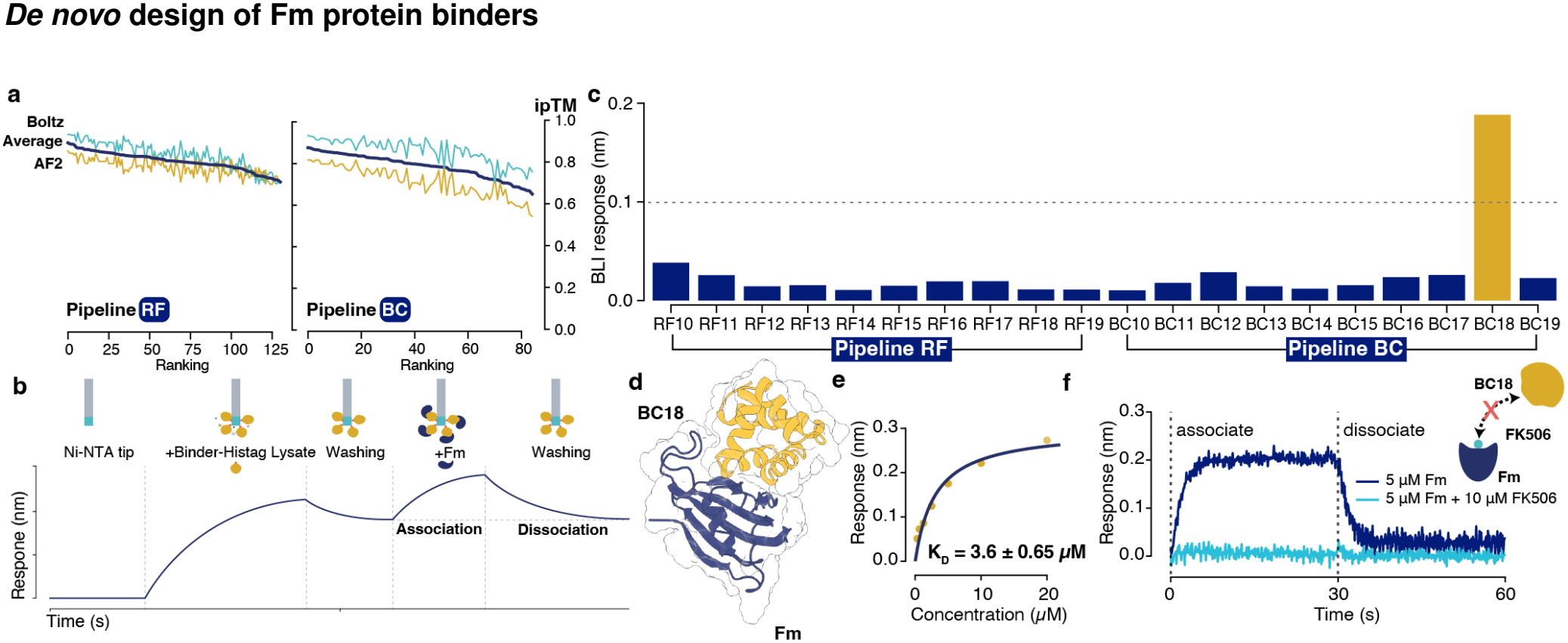
Experimental screening of the first-round designs by BLI. (**a**) Ranking of designed binders by average ipTM predicted by AlphaFold 2 (AF2, yellow) and Boltz-1 (cyan). The solid blue line represents the average ipTM score of the binders and is used for ranking. The top 10 designs from each pipeline were selected for experimental screening. (**b**) Screening strategy for binder candidates using biolayer interferometry (BLI). (**c**) BLI equilibrium response of the 20 binders upon exposure to 2 µM Fm. (**d**) Structural model of the BC18-Fm complex. (**e**) Equilibrium binding response measured by BLI at different Fm concentrations, with the fitted binding curve shown as a solid blue line and the experimental data shown as yellow dots. (**f**) BLI response of BC18 upon exposure to 5 µM Fm (blue line) or to 5 µM Fm and 10 µM FK506 (cyan line). The values are reported as best-fit value *±* standard error. Experiments were performed in duplicate.

### Experimental screening of the first-round designs by BLI

To rapidly screen the binder candidates, we coupled *E. coli* lysates directly to biolayer interferometry (BLI) measurements (**Fig. 2b**). Each binder was expressed with an 8*×*His tag in a 20-mL culture, and the cleared lysate supernatants were diluted and loaded directly onto nickel-loaded biosensor tips. The immobilized binders were washed and then dipped into wells containing Fm at a range of concentrations, allowing all candidates to be screened without purification.

We first screened all binders against a fixed Fm concentration of 2 µM. Out of twenty candidates, only BC18, designed using pipeline BC, gave a response above the 0.1 nm threshold (**Fig. 2c-d**). Titrating Fm and globally fitting the BLI responses to a 1:1 binding model, either from the equilibrium responses or from the association and dissociation kinetics, yielded a dissociation constant (K_D_) of 3.60 µM (**Fig. 2e, S2**). To test whether BC18 binds to the Fm dimerization interface, we competed it against the small molecule FK506, which is known to bind at this interface (26). A two-fold excess of FK506 over Fm totally abolished the BC18-Fm interaction, confirming that BC18 binds the region involved in Fm dimerization, as designed (**Fig. 2f**).

### In silico affinity maturation of the BC18 micromolar binder

In the next stage, we aimed to improve the affinity of BC18 for Fm, using two complementary strategies (**Fig. 3a**). In the first strategy, we first performed a 2 µs-long molecular dynamics simulation (MD) starting from the AF3 model of the BC18-Fm complex. The complex remained largely stable (**Fig. S3a**), with the Root Mean Square Fluctuations (RMSF) of the interface residues remaining below 2 Å. We clustered all conformations generated by MD and used the representative of the most populated cluster as input for *in silico* mutagenesis, using FoldX (31) to predict the change in binding free energy ΔΔ*G* upon mutation (**Fig. S3b**). The ten single-point, interface mutations predicted to stabilize the complex the most were selected for experimental validation.

**Figure 3.**
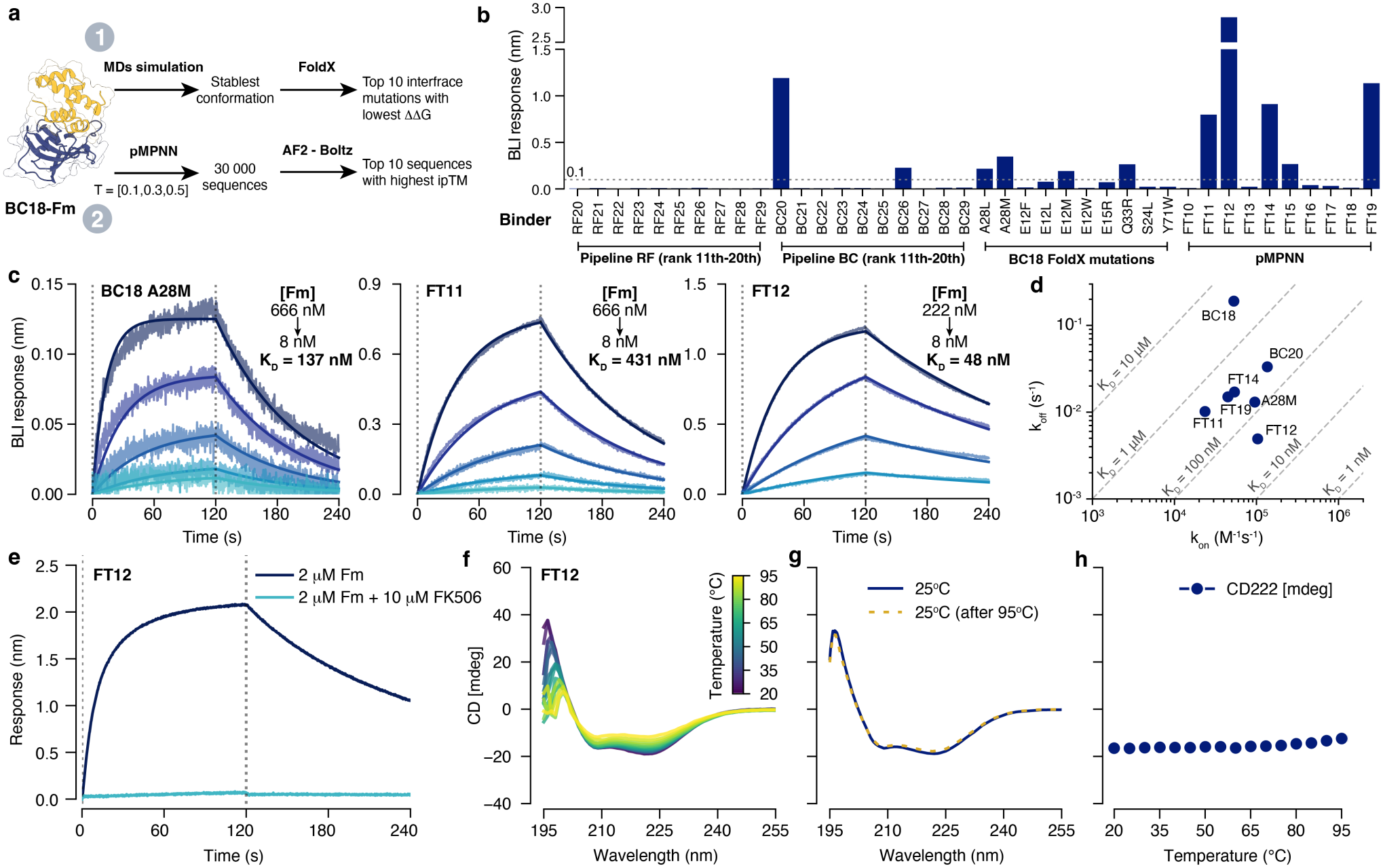
Second round of Fm experimental binder screening by BLI. (**a**) The affinity maturation strategy using (1) molecular dynamics simulations (MDs) coupled with FoldX *in silico* mutation analysis or (2) sequence redesign with soluble proteinMPNN and filtering with AlphaFold 2 (AF2) and Boltz-1. (**b**) Screening results of the second round showing the equilibrium binding response measured by BLI of binders from different strategies (as indicated) exposed to 2 µM Fm. (**c**) Representative BLI sensorgram showing binding kinetics of binders exposed to 3-fold serial dilutions of Fm. Raw data (shaded traces) are overlaid with global 1:1 binding fits (solid lines). Dashed vertical lines denote the association/dissociation boundary. (**d**) Summary of association rates (k_on_) and dissociation rates (k_off_) of the binders with kinetic measurements (refer to **Fig. S2** for detailed kinetics fitting of all binders). The values are reported as best-fit value. Experiments were performed in duplicate. (**e**) BLI response of FT12 upon exposure to 2 µM Fm (blue line) or to 2 µM Fm and 10 µM FK506 (cyan line). Dashed vertical lines denote the association/dissociation boundary. Circular dichroism (CD) experiments of FT12 showing (**f**) the CD spectrum from 20-95 °C, (**g**) superimposed CD spectra of FT12 at 25 °C before (blue line) and after heating to 95 °C (dashed yellow line), (**h**) the CD value at 222 nm as a function of temperature, showing that FT12 does not unfold up to 95 °C.

In the second strategy, we completely redesigned the sequence of BC18 (**Fig. 3a**). Because BC18 was designed using pipeline BC, its interface residues were fixed during the original proteinMPNN step, and only the non-interacting positions were varied (19). We therefore redesigned all positions, including the interface, with extensive sampling using proteinMPNN with the soluble weight version (21, 30). Starting from the AF3 model of the BC18-Fm complex, we generated sequences with proteinMPNN soluble weights at three temperatures (0.1, 0.3 and 0.5), producing 1000 sequences per temperature (21). As in the first round of design, the sequences were predicted and filtered using AlphaFold 2-monomer, AlphaFold 2-multimer, PyRosetta and Boltz-1 (**Fig. 3a**). A total of 323 designs passed all filters, with confidence scores higher than those of the first round (**Fig. S4**). The ten best designs, ranked by the ipTM averaged over AF2 and Boltz-1, were selected for experimental validation and named FT10-FT19.

### Second round of Fm experimental binder screening by BLI

In the second round of BLI screening, we tested 40 designs drawn from four sources: the designs ranked 11th-20th from pipeline RF (RF20-29) and from pipeline BC (BC20-29), the top ten FoldX single-point mutants of BC18, and the top ten proteinMPNN BC18 sequence redesigns (FT10-FT19). As in the first round, all 40 designs were first exposed to 2 µM Fm (**Fig. 3b**). No binder from pipeline RF gave a response above the 0.1 nm threshold, and only two additional designs from pipeline BC, BC20 and BC26, exceeded it. The two affinity-maturation strategies were markedly more successful. Four of the FoldX mutants and five of the proteinMPNN redesigns gave rise to signals above the threshold, resulting in a total of eleven hits.

Six binders were chosen for further titration over a wide range of Fm concentrations to determine their affinities (**Fig. 3c, S2**). Both maturation strategies improved on the 3.6 µM affinity of the parent BC18 binder, but to different extents. The best FoldX mutant, A28M, reached 137 nM, whereas the proteinMPNN redesigns spanned a wider range, from 431 nM (FT11) to 48 nM (FT12), a 75-fold improvement over BC18 and the strongest binder identified in this work.

Because better metrics for identifying true binders have recently been reported (32, 33), we used this set of measured binders and non-binders to reassess our ranking criteria retrospectively. Designs differing only by point mutations were excluded, as co-folding models perform sub-optimally on such variants (34). All designs were re-predicted with AlphaFold 2 and AlphaFold 3, and a panel of metrics was computed (**Fig. S5**). Consistent with previous reports (32, 33), ipSAE and LIS discriminated true binders from non-binders slightly better than the ipTM used for ranking, as judged by average precision, and this held for predictions from both AlphaFold 2 and AlphaFold 3 (**Fig. S5**).

To understand how the point mutation and the sequence redesign improved the affinity of BC18, we compared the AlphaFold 3 models of BC18, BC18 A28M and FT12 in complex with Fm (**Fig. S6a-d**). After superposition on Fm, the point mutant A28M was essentially indistinguishable from BC18, with a C*_α_* RMSD of 0.94 Å over the whole binder and 0.63 Å across the binding interface. The alanine-to-methionine substitution at position 28 does not create additional contacts with Fm. Instead, the longer side chain of M28 packs against the hydrophobic core formed by the two *α*-helices of BC18 at the binding interface, and may therefore stabilize the binding interface of BC18 with Fm (**Fig. S6a-b**). For FT12, the mechanism of affinity enhancement is less clear. FT12 shares only 61% sequence identity with BC18 and differs at 12 interface positions, yet its interface backbone remains almost superimposable with that of BC18 (C*_α_* RMSD 0.60 Å), whereas the non-interacting residues diverge more substantially (C*_α_* RMSD 2.34 Å) (**Fig. S6c-d**). Nevertheless, both improved binders, BC18 A28M and FT12, are predicted to bind the same epitope as BC18, as designed.

We next characterized FT12, the strongest binder, in more detail. FT12 retains the binding mode of BC18 despite its fully redesigned sequence. FK506 competed with FT12 for Fm, and a five-fold excess completely blocked the interaction (**Fig. 3e**), indicating that FT12 also binds to the Fm-Fm dimerization interface. Circular dichroism (CD) experiments confirmed the expected fold of FT12, with the spectral signature of a predominantly *α*-helical bundle (**Fig. 3f**). FT12 was also highly thermostable: CD spectra recorded before and after heating were nearly superimposable (**Fig. 3g**), and following the signal at 222 nm from 20 to 95 °C revealed no transition, indicating that the protein does not unfold below 95 °C (**Fig. 3h**).

In summary, using two complementary AI-guided protein design pipelines and two affinity-maturation strategies, we designed and tested 60 binders against Fm and obtained 7 fully characterized binders spanning nearly two orders of magnitude in affinity, from 48 nM to 3.6 µM, providing a graded toolkit for manipulating condensates in cells.

### Designed Fm binders are recruited to 5Fm condensates in cells and suppress their formation in a concentration- and affinity-dependent manner

To test whether *de novo*-designed binders can modulate synthetic condensates in living cells, we used the multivalent scaffold 5Fm which undergoes concentration-dependent phase separation in mammalian cells, forming micron-scale condensates (**Fig. 1a-b**). Among the binders targeting Fm, we selected BC18 and FT12 for cellular characterization because they display markedly different apparent dissociation constants for Fm, approximately 3.6 µM and 48 nM, respectively (**Fig. 3d, S2**).

We first asked whether the designed binders could recognize 5Fm condensates in cells. HEK-293 cells were co-transfected with emGFP-5Fm and either mCherry-BC18, mCherry-FT12, or the non-binding control protein mCherry-Cp. After 24 hours of expression, cells were fixed and imaged by spinning-disk microscopy. In cells containing emGFP-5Fm condensates, both mCherry-BC18 and mCherry-FT12 co-localized with the condensates and were visibly enriched within the condensed phase, whereas mCherry-Cp remained largely diffuse and showed little condensate enrichment (**Fig. 4a**). For both BC18 and FT12 binders, the mCherry signal was homogeneously distributed within condensates, consistent with efficient partitioning into the condensed phase (**Fig. 4a-b**). This co-localization provides the first in-cell experimental evidence that the designed binders recognize the synthetic 5Fm condensates.

**Figure 4.**
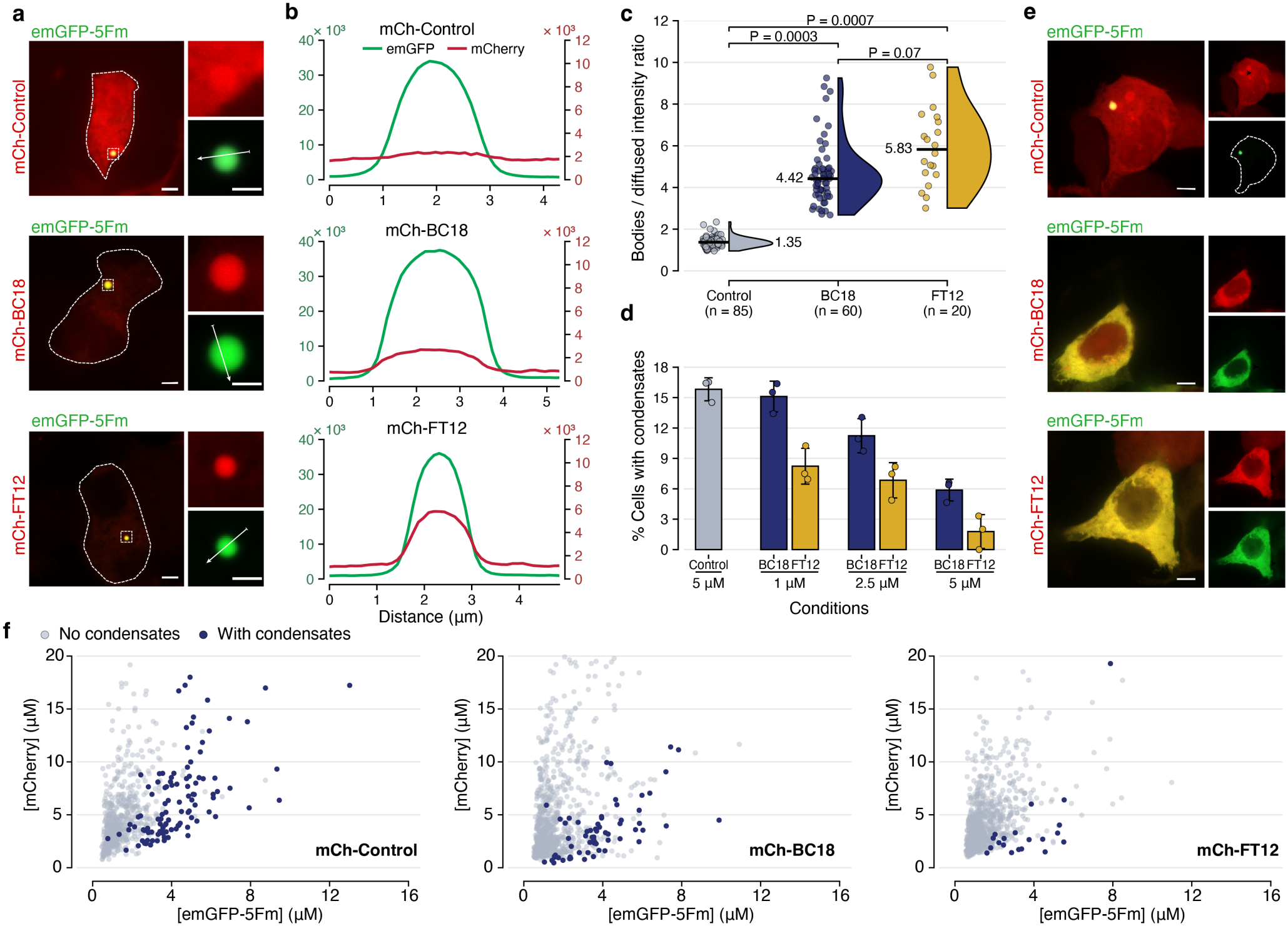
Designed Fm binders are recruited to synthetic condensates in cells and suppress their formation in a concentration- and affinity-dependent manner. (**a**) Representative microscopy images of cells containing condensates, co-expressing emGFP-5Fm with the non-binding control protein Cp (mCh-Control), mCherry-BC18 (mCh-BC18) or mCherry-FT12 (mCh-FT12). BC18 and FT12 colocalize with emGFP-5Fm condensates, whereas the control remains largely diffuse. Dashed lines outline the cell, and dashed boxes mark the condensates shown enlarged on the right. Scale bar, 5 µm (full image) and 2 µm (zoom-in). (**b**) Intensity plotting (arbitrary units) of emGFP intensity from emGFP-5Fm condensates and mCherry intensity from control, BC18, and FT12 condensates, measured along the arrows shown in (**a**). (**c**) Quantification of mCherry enrichment in emGFP-5Fm condensates for control protein, BC18 and FT12. Enrichment was calculated as the ratio of mCherry intensity inside condensates to diffuse cytoplasmic mCherry intensity. Each dot is one cell, the half-violin shows the distribution, and the solid lines indicate the median values of the enrichment for different conditions with n representing the total number of cells analyzed for each condition. *P* values were calculated using a two-tailed Student’s t-test on per-experiment values (n = 3 independent experiments for all conditions except FT12, for which n = 2, cells were nested within experiments). (**d**) Fraction of condensate-positive cells as a function of intracellular mCherry-tagged binder concentration for Cp, BC18, and FT12. Data are represented as mean values *±* standard deviation of three independent experiments, shown as individual dots. (**e**) Representative microscopy images of HEK-293 cells without condensates, co-expressing the same constructs at a lower expression level and displayed as in (**a**). The merged image is shown on the left and the separate mCherry (red) and emGFP (green) channels on the right. Scale bar, 5 µm. (**f**) Single-cell analysis of cytoplasmic emGFP-5Fm concentration and mCherry-tagged protein concentration. Cells are classified as condensate-positive (blue dots) or condensate-negative (gray dots).

We next quantified this recruitment using an enrichment ratio, defined as the mCherry intensity inside condensates divided by the diffuse cytoplasmic mCherry intensity. mCherry-Cp showed only weak apparent enrichment, with a ratio of approximately 1.35, likely reflecting nonspecific partitioning (**Fig. 4c**). In contrast, mCherry-BC18 and mCherry-FT12 were strongly enriched in emGFP-5Fm condensates, with ratios of approximately 4.42 and 5.83, respectively (**Fig. 4c**). Both designed binders were therefore recruited to condensates in a manner consistent with binding to the Fm scaffold.

To test whether the stronger enrichment of the binders relative to Cp simply reflected higher expression, we computed the total mCherry fluorescence intensity at the single-cell level for each condition. These fluorescence values were converted into intracellular concentrations using an *in vitro* fluorescence calibration performed under matched imaging conditions (**Fig. S7a-d**). This analysis allowed us to compare binder and control concentrations across matched expression ranges, and confirmed that the observed differences in condensate enrichment were not explained by differences in the expression level of the mCherry-tagged proteins (**Fig. S7b**). Interestingly, despite their large difference in apparent *in vitro* affinity, BC18 and FT12 showed relatively similar enrichment in 5Fm condensates. This suggests that recruitment is not determined by 1:1 binding affinity alone, but may also be limited by binding-site accessibility or saturation within the condensed phase.

Having established that both binders are recruited, we next asked whether this recruitment altered the ability of the 5Fm scaffold to form condensates. In control cells co-expressing mCherry-Cp and emGFP-5Fm, condensates were present in approximately 16% of transfected cells, consistent with phase separation occurring only above a concentration threshold of 5Fm (**Fig. 4d**). By comparing the distribution of diffuse emGFP-5Fm signal in cells with and without visible condensates, we estimated an apparent intracellular saturation concentration for 5Fm phase separation, C_sat_, of approximately 3.8 µM (**Fig. S7c**).

Against this baseline, we found that co-expression of mCherry-BC18 reduced 5Fm condensate formation in a concentration-dependent manner (**Fig. 4d**). At low mCherry-BC18 levels, approximately 1 µM, the fraction of condensate-positive cells remained close to the control condition, at approximately 15% (**Fig. 4d**), and mCherry-BC18 co-localized with emGFP-5Fm condensates, consistent with client-like recruitment. Increasing mCherry-BC18 concentration to 2.5 µM and 5 µM progressively reduced the fraction of cells forming condensates to approximately 11% and 6%, respectively (**Fig. 4d**).

We then asked whether the higher-affinity binder mCherry-FT12 produced stronger suppression. Over the same concentration range, increasing mCherry-FT12 expression from 1 µM to 2.5 µM and 5 µM reduced the fraction of condensate-positive cells to approximately 8%, 7% and 2%, respectively (**Fig. 4d**). Importantly, emGFP-5Fm expression was comparable across all conditions, indicating that the reduced condensate formation was not due to lower scaffold expression (**Fig. S7c**). Together, these data show that both BC18 and FT12 suppress condensate formation, with FT12 producing the stronger inhibition, consistent with its higher *in vitro* affinity for Fm.

### Designed binders show concentration-dependent client-to-inhibitor behavior

To relate condensate formation to intracellular binder expression levels, we analyzed the distributions of cytoplasmic emGFP-5Fm and mCherry-tagged protein concentrations at the single cell level and for each condition: Cp, BC18, and FT12. Cells were classified as condensate-positive or condensate-negative (**Fig. 4e-f**). This analysis revealed that, in the case of mCherry-Cp, both condensate-positive and condensate-negative cells displayed a broad range of Cp concentrations (**Fig. 4f**). In contrast, condensate-positive cells showed a shift toward lower mCherry-BC18 or mCherry-FT12 concentrations, whereas higher intracellular concentrations of either designed binder were associated with a reduced probability of condensate formation (**Fig. 4f**). These data support a concentration-dependent model in which low binder levels permit recruitment into 5Fm condensates, whereas higher binder levels suppress condensate formation.

Live-cell imaging further showed that binder recruitment occurred dynamically. In cells co-expressing emGFP-5Fm and mCherry-tagged binders, mCherry signal became enriched in 5Fm condensates after binder fluorescence became detectable (**Fig. S8**). These observations are consistent with the idea that designed binders can initially behave as clients of 5Fm condensates at low expression levels.

Together, these results show that *de novo*-designed Fm binders act as concentration-dependent modulators of synthetic 5Fm condensates in cells. At low expression levels, BC18 and FT12 are recruited to 5Fm condensates and behave as clients. At higher expression levels, they reduce the probability of condensate formation, with FT12 producing stronger inhibition than BC18, consistent with its higher *in vitro* affinity for Fm. These observations support a model in which increasing binder occupancy reduces the effective availability of Fm interaction sites required for multivalent 5Fm assembly.

### Ultra coarse-grained simulations of 5Fm condensates reveal the principles of binder enrichment and condensate dissolution

To gain further insight into the molecular basis of 5Fm phase separation, alone and in the presence of binders, we simulated 5Fm condensates using a minimalistic, ultra coarse-grained model based on patchy particles (35), in which each Fm domain is represented by a repulsive core carrying a single interactive patch (**Fig. 5a**). We tuned the interactions to reproduce the experimental Fm-Fm dimerization K_D_ (26) and the geometrical constraints of the chain (**Fig. S9**), while preserving the 1-to-1 stoichiometry of Fm-Fm interaction (36). Phase coexistence simulations based on a slab configuration (37–39) show the stabilization of a 5Fm condensed phase (**Fig. 5b**) which displays a fluid-like, dynamic behavior. The model yields a C_sat_ of approximately 25-30 µM, within an order of magnitude of the C_sat_ we observed in cells (**Fig. 4f**).

**Figure 5.**
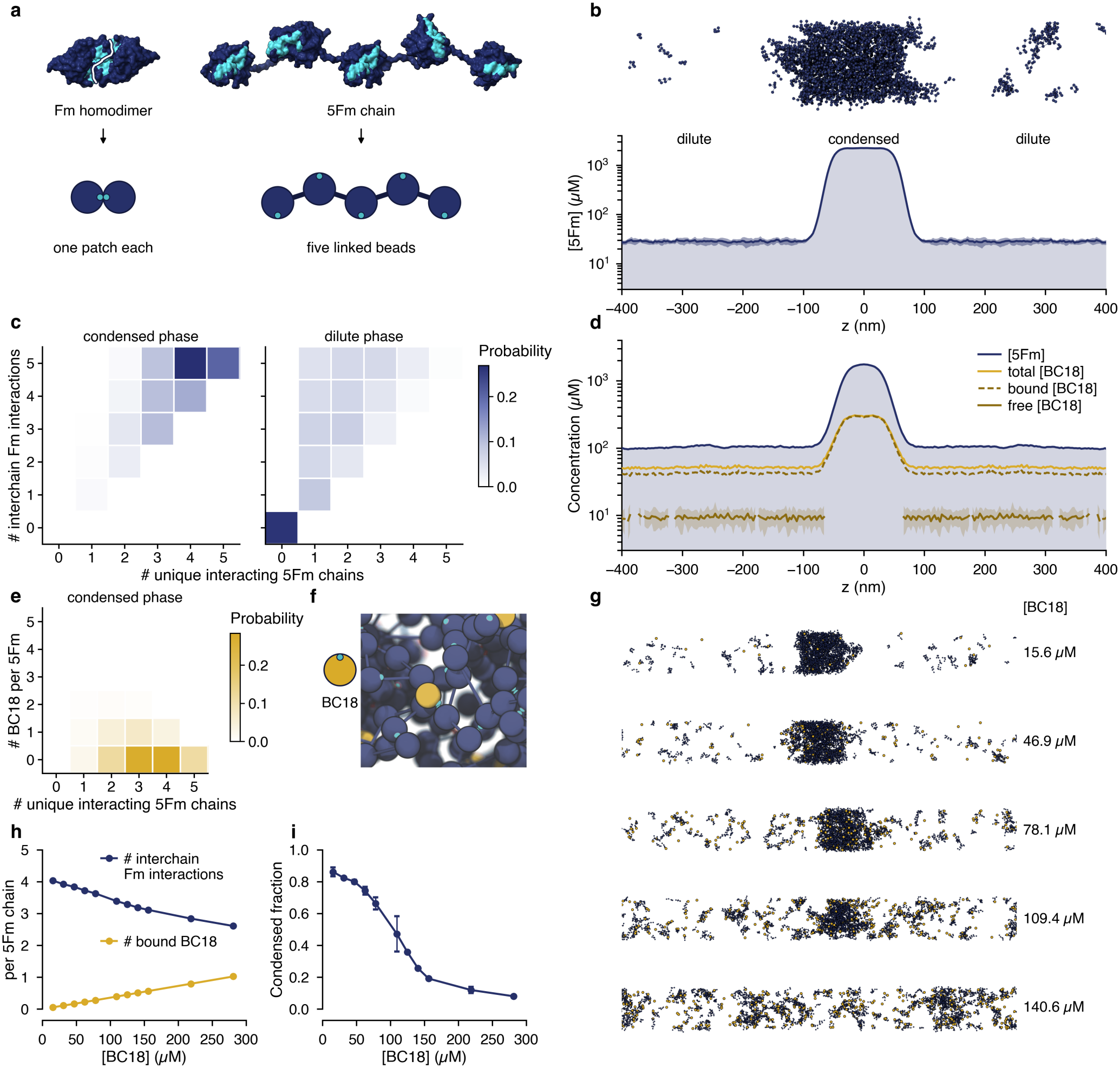
Ultra coarse-grained simulations of 5Fm condensates reveal the principles of binder enrichment and condensate dissolution. (**a**) The Fm homodimer (PDB 1EYM) and an extended conformer of the 5Fm chain (AF3 model), drawn to the same scale, with the corresponding ultra coarse-grained representations. Interacting residues are cyan and the rest of the protein blue. (**b**) Snapshot of a phase-separated system with the 5Fm concentration profile without binder. (**c**) Joint probability distributions of the number of interchain Fm interactions per 5Fm chain and the number of unique 5Fm chains it interacts with, shown separately for the condensed and dilute phases. (**d**) Spatial concentration profiles along the simulation box for 5Fm in the presence of BC18, showing 5Fm together with total, bound and free BC18. Unbound BC18 proteins are few and are found only in the dilute phase. Shading on the free BC18 profile is the propagated error. (**e**) Joint probability distribution of the number of BC18 bound per 5Fm chain and the number of unique 5Fm chains it interacts with, in the condensed phase. (**f**) Snapshot of the connectivity inside the condensate. BC18 is shown as the same patchy particle drawn in (**a**), in yellow. (**g**) Simulation snapshots at increasing BC18 concentrations, from 15.6 to 140.6 µM. BC18 is shown as yellow spheres. (**h**) Number of Fm domains per 5Fm chain engaged in an interchain interaction (blue), and number of bound BC18 per 5Fm chain (yellow), as a function of BC18 concentration. (**i**) Fraction of 5Fm chains belonging to the largest cluster, used as a measure of phase separation, as a function of BC18 concentration. Data in (**h**) and (**i**) are mean *±* standard deviation of n = 2 independent simulation replicas.

We then examined the network topology of the condensed phase. Phase separation is accompanied by a shift from intrachain to interchain Fm-Fm binding (**Fig. S10a**). The joint distribution of interchain Fm interactions and chain connectivity in the two phases further illustrates this balance (**Fig. 5c**). In the condensed phase, most 5Fm chains have all five Fm domains engaged in interchain interactions and are connected, on average, to four unique 5Fm chains, revealing the formation of an extended interchain network. In the dilute phase, the equilibrium is shifted toward monomeric chains, dimers and low-order oligomers, and a substantial fraction of Fm domains are unbound (**Fig. 5c, S10b**). These observations indicate that phase separation is driven by the energetic gain associated with interchain networking, which maximizes the number of Fm domains engaged in favorable interactions.

We next introduced ultra coarse-grained binders with an affinity matching the order of magnitude of the BC18 dissociation constant (**Fig. 5d-g, S9**). Consistent with *in vivo* observations, the BC18 particles enrich within the condensate and exist almost exclusively in the 5Fm-bound state (**Fig. 5d**). Notably, despite this enrichment, their partition coefficient is lower than that of the 5Fm chains (**Fig. S10c**). Even at a low fraction of binder-occupied Fm domains, binder incorporation noticeably reshapes the condensed-phase network, shifting the per-chain connectivity distribution from 4-5 unique 5Fm chains in the binder-free system (**Fig. 5c**) towards 3-4 in the presence of BC18 (**Fig. 5e**).

Consistent with the inhibitory effect of binders on condensate formation observed in cells (**Fig. 4d**), our simulations reveal that increasing BC18 concentration progressively dissolves the condensate (**Fig. 5g-i**), by competing for Fm interaction sites and disrupting the network that sustains phase separation. Interestingly, raising the binder concentration from 15.6 to 140.6 µM lowers the number of interchain Fm interactions by less than one per 5Fm chain, from 4.0 to 3.2 (**Fig. 5h**), yet over the same range the condensed fraction falls from 0.86 to 0.26 (**Fig. 5i**). At the highest tested concentration of BC18 (281.2 µM), the condensate is almost completely dissolved, with a condensed fraction of only 0.08. The condensed phase therefore depends steeply on crosslink density, and removing a small number of interchain interactions is sufficient to dissolve the condensate.

### Programmable RNA recruitment to synthetic condensates using designed protein binders

Having established that designed Fm binders can recognize and regulate synthetic condensates, we next investigated whether they could also be used to functionalize these condensates by recruiting specific RNA molecules. To this end, we developed a modular strategy in which condensate-targeting binders were fused to an RNA-binding protein (**Fig. 6a**). Specifically, BC18 and FT12 were fused to a tandem dimer of the MS2 coat protein (tdMCP), generating tdMCP-emGFP-BC18 and tdMCP-emGFP-FT12 constructs capable of recognizing RNA molecules containing MS2 stem loops.

**Figure 6.**
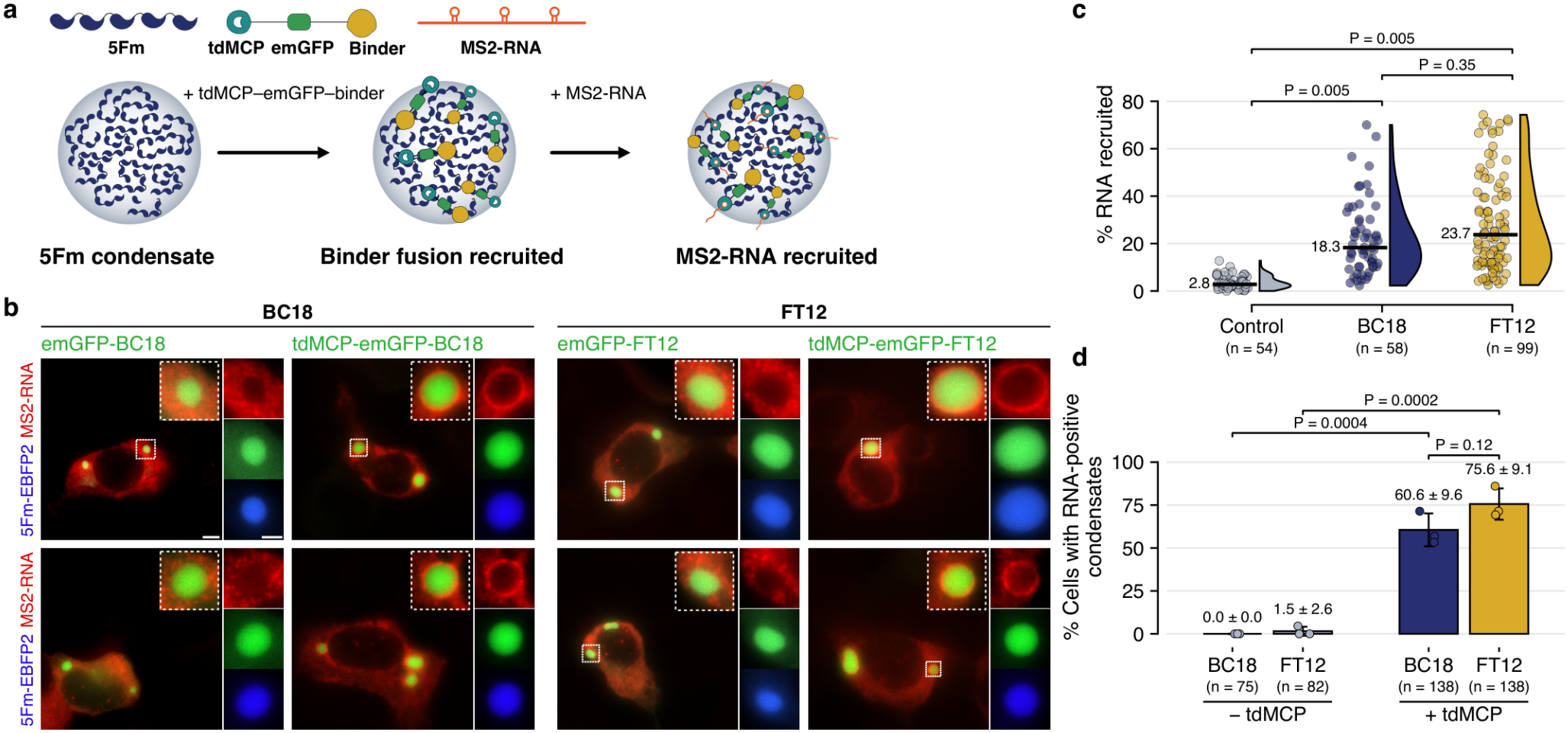
Programmable RNA recruitment to synthetic condensates using designed protein binders. (**a**) Strategy for recruiting RNA to 5Fm condensates. The designed binder is fused to emGFP and a tandem dimer of the MS2 coat protein (tdMCP). The binder-tdMCP fusion is recruited to the 5Fm condensate, which in turn recruits MS2-RNA. (**b**) Representative fluorescence microscopy images of cells co-expressing 5Fm-EBFP2 (blue), MS2-RNA (red) and either the emGFP-binder fusion (emGFP-BC18, emGFP-FT12) or the tdMCP-emGFP-binder fusion (tdMCP-emGFP-BC18, tdMCP-emGFP-FT12) (green). Dashed boxes mark the condensate shown enlarged in the inset. Scale bars: 5 µm (cell), 2 µm (zoom-in). (**c**) Quantification of the percentage of MS2-RNA molecules recruited on condensates, for the tdMCP-emGFP-binder fusions and for the tdMCP-less control. Each dot represents one cell, the half-violin shows the distribution and the solid line indicates the median, from three independent experiments. (**d**) Fraction of cells whose 5Fm condensates contained detectable MS2-RNA, for the emGFP-binder fusions lacking tdMCP (*−* tdMCP) and for the tdMCP-emGFP-binder fusions (+ tdMCP). Bars are the mean *±* standard deviation of three independent experiments, shown as individual dots, with n representing the total number of cells analyzed for each condition. *P* values in (**c**) and (**d**) are from two-tailed Student’s t-test on the per-experiment values (n = 3 independent experiments, cells nested within experiments), with exact *P* values shown.

Cells were co-transfected with the 5Fm scaffold, either tdMCP-emGFP-BC18 or tdMCP-emGFP-FT12, and an RNA construct containing MS2 stem loops (MS2-RNA). Single-molecule fluorescence *in situ* hybridization (smFISH) analysis revealed a pronounced accumulation of MS2-RNA at the periphery of 5Fm condensates in the presence of either binder fusion, demonstrating that both designed binders could mediate RNA recruitment (**Fig. 6b**).

Quantification of the MS2-RNA molecules associated with 5Fm condensates or dispersed through the cytoplasm showed that a median of 18.3 % and 23.7 % of the MS2-RNA was recruited in cells expressing tdMCP-emGFP-BC18 and tdMCP-emGFP-FT12, respectively, against 2.8 % in cells expressing the tdMCP-less control (**Fig. 6c**). This corresponds to a median of 134 recruited and 615 dispersed RNA molecules per cell for tdMCP-emGFP-BC18, and 111 recruited and 562 dispersed molecules per cell for tdMCP-emGFP-FT12. The total number of MS2-RNA molecules per cell was comparable across the three conditions (median 810, 733 and 667 molecules for BC18, FT12 and the control), indicating that the differences in recruitment do not reflect differences in RNA abundance (**Fig. S11**).

In contrast, RNA recruitment was essentially abolished when BC18 or FT12 lacked the tdMCP domain: MS2-RNA was detected in the condensates of 60.6 *±* 9.6 % and 75.6 *±* 9.1 % of cells expressing tdMCP-emGFP-BC18 and tdMCP-emGFP-FT12, respectively, but in 0.0 *±* 0.0 % and 1.5 *±* 2.6 % of cells expressing the corresponding tdMCP-less fusions (**Fig. 6d**, n = 3 independent experiments). This demonstrates that RNA recruitment requires the RNA-binding module.

Together, these results extend the applications of designed Fm binders beyond the regulation of condensate assembly.

By coupling a condensate-targeting binder to an RNA-binding protein, we demonstrate a strategy for engineering the molecular composition of synthetic condensates through independently encoded functional modules. This approach provides a framework for developing programmable condensates capable of selectively recruiting RNA molecules, without redesigning the phase-separating scaffold.

## DISCUSSION

In recent years, numerous synthetic condensate systems have been introduced, employing scaffolds ranging from disordered protein regions to concatenated folded proteins, RNAs, and DNAs, obtained either by re-engineering natural scaffolds (10, 12, 24, 40, 41) or by *de novo* design (5, 42, 43). Here, we demonstrate that *de novo* designed protein binders can serve as genetically encodable modulators of condensates, extending the programmability of synthetic condensates beyond the scaffold itself. By targeting the Fm dimerization interface within the multivalent 5Fm scaffold, we generated binders spanning a wide range of affinities. In mammalian cells, these binders acted as either clients or inhibitors of 5Fm condensates, depending on their expression level. Moreover, coupling the binders to an RNA-binding module further enabled selective recruitment of MS2-tagged RNA to condensate surfaces. Thus, a single scaffold-targeting protein can regulate both condensate assembly and condensate composition.

To identify these binders, we integrated multiple AI-assisted design pipelines into a unified design-and-screening campaign. This workflow identified an initial hit, BC18, which was subsequently affinity-matured to generate FT12, improving affinity by nearly two orders of magnitude. Running both generators within the same campaign also enabled a matched comparison of their performance. Across two rounds of 20 designs per pipeline, BindCraft yielded three hits, whereas RFdiffusion produced none. Although we did not account for differences in GPU consumption between the two approaches, the higher hit rate observed for BindCraft is consistent with a recent independent benchmark (44).

Quantitative characterization of BC18 and FT12 in cells provides insight into how binder affinity and concentration translate into condensate modulation. At low expression levels, both binders were enriched in 5Fm condensates. As binder expression increased, condensate formation was progressively suppressed, with the higher-affinity binder FT12 producing a stronger effect than BC18 (**Fig. 4**). This concentration-dependent shift from recruitment to inhibition experimentally recapitulates the previously proposed framework of client-scaffold interactions in condensates (15). Notably, despite its substantially higher binary affinity for Fm, FT12 showed condensate enrichment only slightly higher than that of BC18 (**Fig. 4c**). Condensate partitioning therefore cannot be interpreted as a direct readout of binary binding affinity which likely also depends on local scaffold concentration, binding-site accessibility, and scaffold occupancy (8, 15).

Ultra coarse-grained simulations of 5Fm condensates provide a physical basis for this concentration-dependent suppression. Parameterized only against the measured Fm-Fm dimerization affinity and the geometry of the 5Fm chain, the simulation reproduces phase separation at a C_sat_ within an order of magnitude of the value observed in cells, and shows that the condensed phase is sustained by an extended network in which most Fm domains engage a domain on a neighboring chain. Because the stability of this network depends steeply on crosslink density, binders occupying only a small fraction of Fm domains are sufficient to dissolve the condensate. Together, these observations suggest two parameters for programming condensate behavior: binder affinity can tune the strength of condensate inhibition, while binder expression can determine whether recruitment or inhibition predominates. A lower-affinity binder may serve primarily as a recruited client across a wide range of expression levels, whereas a higher-affinity binder may disrupt condensates more effectively as its expression increases. Thus, selecting binder affinity and controlling expression together could provide a means of shifting a designed binder from condensate client to condensate inhibitor.

Using designed proteins as condensate modulators offers other practical advantages for condensate engineering. First, binders are modular and can be fused to functional partners. As proof of concept, we fused BC18 or FT12 to a tandem MS2 coat protein, promoting the recruitment of MS2-containing RNA, which smFISH detected predominantly at the condensate periphery. Independently encoded binders therefore offer an additional way to add cargos to an established synthetic condensate without rebuilding its multivalent scaffold, in contrast to strategies in which the functional module is fused directly to the scaffold (13, 23, 25). Second, because binders are genetically encoded, condensates can be controlled at the transcriptional or translational level simply by controlling binder expression, placing condensate assembly downstream of any promoter, inducible system, or cell-state-dependent circuit (45). The strategy established here should extend to other condensates organized around folded interaction modules, such as SIM-SUMO or PDZ-PBM systems (46, 47).

The strategy established here opens several avenues for further investigation. The 5Fm system provides a well-defined experimental platform for dissecting the molecular principles of binder-mediated condensate regulation and exploring their extension to more complex condensates, including endogenous ones. Building on the observed affinity- and concentration-dependent modulation, future studies could systematically investigate how binder affinity, valency, stoichiometry, and geometry shape condensate phase behavior. In particular, reconstituted in vitro phase-separation assays with purified scaffolds and designed binders would enable a quantitative characterization of phase boundaries, scaffold partitioning, and condensate material properties. The series of binders developed here, spanning a broad range of affinities, provides a molecular toolkit for addressing these questions and establishing quantitative design principles for the programmable control of biomolecular condensates.

Together, our findings establish *de novo*-designed binders as versatile molecular tools for controlling and functionalizing synthetic biomolecular condensates without modifying their underlying scaffold, opening potential applications for synthetic biology and the mechanistic study of phase separation.

## METHODS

### *De novo* protein design

For pipeline BC, the binders for Fm were designed using BindCraft (19). The input structure was the AlphaFold 3 model (17) of Fm, with hotspots set at residues 37 and 57. The binder size was set to a range of 50-100 residues. All other settings were kept as defaults. A total of 100 designs were generated with BindCraft.

For pipeline RF, the binders for Fm were designed using RFdiffusion (20). The input structure and the hotspot positions were identical to those used in pipeline BC. A total of 1000 trajectories were launched to design the backbone. Sequence generation was performed using soluble proteinMPNN (21) at a temperature of T = 0.1. The filtering and ranking steps were set similarly to those in the BindCraft pipeline. Ultimately, 646 structures passed all filters.

Binders from both pipeline RF and pipeline BC were re-predicted in complex with Fm using Boltz-1 (18), and ranked by the ipTM averaged over Boltz-1 and AlphaFold 2. Designs were additionally filtered on Boltz-1 confidence metrics:

- ipTM *≥* 0.7
- pTM *≥* 0.6
- pDE *≤* 0.5 Å
- ipDE *≤* 3.5 Å
- RMSD between the AlphaFold 2 and Boltz-1 models *≤* 3.5 Å

### Atomistic molecular dynamics simulation of BC18-Fm complex

The AlphaFold 3 model of the FKBP12-BC18 binder complex was used as the starting structure. Hydrogen atoms were added and the system was parameterized using the AMBER99SB-ILDN force field (48) with the TIP3P water model (49) via the pdb2gmx function in GROMACS 2022.5 (50). The protein complex was solvated in a triclinic box with a minimum distance of 1.0 nm from the solute to the box edge, and the system was neutralized and brought to 0.15 M KCl concentration.

Energy minimization was performed using the steepest descent algorithm. Position-restrained equilibration was carried out in two successive 10 ns phases: an NPT phase using the V-rescale thermostat (51) and Berendsen barostat (52) at 300 K and 1 bar, followed by an NVT phase at 300 K. Production MD was then performed in the NVT ensemble for 2 µs at 300 K.

Throughout all simulation stages, bond lengths involving hydrogen atoms were constrained using the LINCS algorithm (53), and long-range electrostatics were handled with the Particle Mesh Ewald method (54) with a real-space cutoff of 0.9 nm. Van der Waals interactions used a force-switch scheme with a cutoff of 0.9 nm. The integration time step was 2 fs. Simulations were run on an NVIDIA A100 GPU. RMSF analysis and conformational clustering (GROMOS algorithm (55), Calpha RMSD cutoff 0.2 nm) were performed using MDAnalysis (56) and GROMACS, respectively.

### FoldX Saturation Mutagenesis

Computational saturation mutagenesis was performed using FoldX 4.1 (31) on the major MD cluster conformation. All positions were exhaustively scanned, and ΔΔ*G* values (kcal/mol) were computed using the standard rotamer library. Interface residues were defined as positions in the binder with any atom within 5 Å of the target. Results were visualized as position *×* amino acid heatmaps.

### Ultra coarse-grained simulations of 5Fm chains

#### Model Architecture and Non-Bonded Interactions

Each Fm domain monomer was modeled as a two-particle unit comprising a repulsive core particle and an interactive patch particle. Non-bonded interactions were described using an Ashbaugh-Hatch potential (57), with the following functional form:

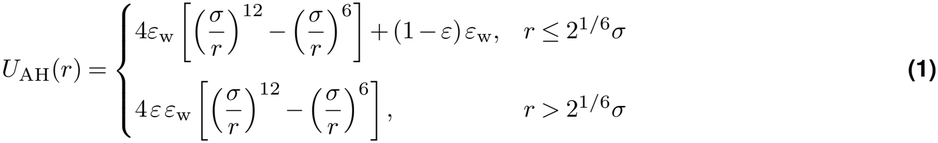

The core was parameterized with a diameter *σ*_C_ = 2.8 nm, a reference/wall energy scale *ε*_w_ = 15 kJ/mol, and a scaling/interaction parameter *ε* = 1 kJ/mol, to keep only the excluded volume. The size of the patch was scaled down by a factor of 0.2 relative to the core and positioned at 0.82 *σ*_C_/2 from the core’s center. Together, the patch size and offset enforce exclusively monovalent binding in both Fm-Fm and Fm-binder interactions and prevent trimer formation. For the patches, *ε*_w_ was set at 1 so that attraction is governed directly by *ε*. For the chain monomers, *ε* = 50 kJ/mol was the best fit to the experimental dissociation constant (26). Competitive binders were constructed identically to the Fm monomers, except with a stronger attractive interaction with Fm monomers, set to *ε* = 56 kJ/mol, and no attractive self-interaction between binders. Non-bonded cut-off was set at 1.2 times the diameter of the core, resulting in a value of 3.36 nm.

#### Chain Connectivity and Angular Restraints

Each 5Fm chain was organized linearly: the three central monomers were bonded to both adjacent monomers, whereas the two terminal monomers were bonded to a single neighbor; each monomer was also linked to its corresponding patch. Inter-monomer bonds were modeled using a flat-bottom harmonic potential with parameters r_0_ = 4.0 nm, r_1_ = 4.75 nm, and force constant k = 3 kJ/mol. Conformational restraints were parameterized against a CALVADOS3-derived (58) model of the full chain. Structural angles were enforced with a custom cosine potential, to avoid the strong penalization of tails typical of a harmonic potential.

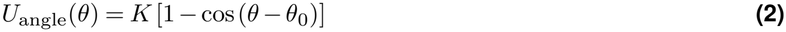

We defined three distinct angle potentials.

- Backbone angles: Defined across three consecutive monomers along the chain, with an equilibrium angle of 180^◦^ and force constant K = 2.5 kJ/mol
- Tilt angle (forward): this potential acts on Patch_n_ - Core_n_ - Core_(n+1)_ triplets, with equilibrium angle 135^◦^, K = 6.5 kJ/mol
- Tilt angle (backward): as above, but in the opposite directional sense (Patch_n+1_ - Core_n+1_ - Core_n_), with equilibrium angle 90^◦^, K = 6.5 kJ/mol.

#### Parametrization of Chain Geometry Against a CALVADOS-Derived Reference

To parameterize the bonded and angular potentials of the coarse-grained 5Fm chain, we generated a conformational reference from the experimental construct sequence, comprising the five Fm domains, linkers, and GFP. An initial atomistic structure of this construct was predicted with AlphaFold and used to initialize simulations in a modified CALVADOS 3 model (58) in which all attractive interactions were removed, leaving only excluded-volume repulsion. From these reference trajectories, we extracted the distributions of four geometric features: monomer-monomer distances, tilt angles, backbone angles and dihedral angles. Because the measured dihedral angle distributions were flat (showing no preferred torsional bias), dihedral potentials were omitted from the patchy-particle chain model. We then ran patchy-particle chain simulations and iteratively adjusted the bonded and angular parameters until the resulting distributions showed satisfactory overlap with the CALVADOS-derived reference distributions (**Fig. S9b**).

#### Calibration of patch interaction strengths (ε)

To calibrate the attractive interaction parameters (*ε*) for Fm-Fm and Fm-binder contacts, we mapped the resulting dissociation constant (K_D_) as a function of *ε* (**Fig. S9a**). This calibration allowed us to select *ε* values matching the experimental Fm dimerization K_D_ for self-association and the BC18 binder dissociation constant for binder-monomer interactions.

#### Simulation setup

All system topologies and simulation scripts were prepared with a custom Python workflow built on OpenMM (59), using default OpenMM constraint handling. Simulations were run at 293.15 K (20 °C) with a Langevin integrator (Δ*t* = 0.05 ps; friction coefficient: 0.01 ps^-1^). We set up slab simulations with boxes containing 800 chains. Binder-free controls were simulated at approximately 250 µM with lateral box dimensions of 70 nm, 80 nm, and 90 nm to check for finite-size effects; binder-containing simulations used an 80 nm *×* 80 nm *×* 830 nm box.

Multi-chain simulations were run directly from their initial configurations without separate pre-production equilibration runs. The initial configuration was obtained applying a flat-bottomed potential to the central region of the box. Two independent replicas were simulated for every system. Rather than using a fixed equilibration cutoff, convergence was assessed case-by-case on the slowest-converging observable, the dilute-phase concentration, and production observables were sampled only after convergence was reached. All simulations ran for 1.6 *×* 10^9^ steps (1.6 billion steps), with trajectory frames saved every 100,000 steps.

Critical concentrations were extracted by fitting a hyperbolic tangent (tanh) function to the density profile, re-centered in the simulation box every 20 frames. For monomer contacts and chain connectivity: two monomers were considered connected when their interaction energy was below *−*20 kJ/mol (less than *−*20 kJ/mol). Partition coefficients were computed as the ratio of the concentration in the condensed phase to the concentration in the dilute phase.

### Plasmid constructs

All binder plasmids were synthesized and sequence-verified by GeneUniversal. The protein-coding sequences of all binders were subcloned into the pET-28b(+) plasmid, which encodes an N-terminal 8*×*His tag followed by a TEV protease cleavage site. For FKBP12 F36M (Fm), the coding sequence was subcloned into the pMAL-c5x vector, providing an N-terminal MBP tag and a TEV protease cleavage site.

### Protein expression and purification

#### FKBP12 F36M (Fm)

The plasmid encoding Fm was transformed into *E. coli* BL21 cells. Cultures were grown at 37 °C in LB medium supplemented with 75 µg mL^−1^ ampicillin until the optical density at 600 nm reached 0.6. Protein expression was induced with 0.5 mM isopropyl *β*-D-1-thiogalactopyranoside (IPTG), and the culture was incubated overnight at 16 °C. Cells were harvested by centrifugation at 10000*×g* for 30 min at 4 °C and lysed by sonication in lysis buffer (50 mM Tris-HCl pH 7.5, 300 mM NaCl, 1 mM DTT, 5% (v/v) glycerol). The clarified lysate was obtained by centrifugation at 10000*×g* for 45 min at 4 °C and loaded onto a pre-packed MBPTrap^TM^ HP 5 mL column pre-equilibrated with buffer A (25 mM Tris-HCl pH 7.5, 50 mM NaCl, 1 mM DTT) at a flow rate of 1 mL/min. The column was washed with 20 column volumes of buffer B (25 mM Tris-HCl pH 7.5, 1000 mM NaCl, 1 mM DTT), and the protein was eluted with 100% buffer C (25 mM Tris-HCl pH 7.5, 300 mM NaCl, 30 mM maltose, 1 mM EDTA). Fractions containing the protein of interest were pooled, concentrated, and further purified by size-exclusion chromatography on a Superdex 200 26/60 column pre-equilibrated with buffer A. Fractions corresponding to the main peaks were identified by a 5-15% precast SDS-polyacrylamide gel, pooled, and concentrated using a 30 kDa MWCO concentrator. Protein concentrations were determined on a NanoDrop spectrophotometer (Thermo Fisher Scientific) by measuring absorbance at 280 nm and the calculated extinction coefficients.

#### Binder protein expression and purification

Plasmids encoding the binders were transformed into *E. coli* BL21 cells. A 1 mL overnight preculture was grown at 37 °C in LB medium containing 75 µg mL^−1^ kanamycin. The next day, the preculture was diluted into 20 mL fresh LB medium with kanamycin and grown at 37 °C until the optical density at 600 nm reached 0.6. Protein expression was induced with 0.5 mM IPTG, and cultures were incubated overnight at 16 °C. Cells were harvested by centrifugation at 10000*×g* for 30 min at 4 °C and lysed by sonication in 4 mL lysis buffer (50 mM Tris-HCl pH 7.5, 300 mM NaCl, 1 mM DTT, 5% (v/v) glycerol).

For FT12, the binder expression was scaled up to 1 L of LB and was further purified. The clarified lysate containing FT12 was obtained by centrifugation at 10000*×g* for 45 min at 4 °C and loaded onto a pre-packed HisTrap^TM^ HP 5 mL column pre-equilibrated with buffer A (25 mM Tris-HCl pH 7.5, 50 mM NaCl) at a flow rate of 1 mL/min.

The column was washed with 20 column volumes of buffer B (25 mM Tris-HCl pH 7.5, 1 M NaCl, 10 mM imidazole), and the protein was eluted with 100% buffer C (25 mM Tris-HCl pH 7.5, 300 mM NaCl, 350 mM imidazole). Fractions containing the protein of interest were pooled, concentrated, and further purified by size-exclusion chromatography on a Superdex S75 26/60 column pre-equilibrated with buffer A. Fractions corresponding to the main peak were identified on a 5-15% precast SDS-polyacrylamide gel, pooled, and concentrated using a 3 kDa MWCO concentrator.

### Biolayer Interferometry (BLI) experiments

BLI measurements were performed on an Octet RED384 system (Sartorius) at 25 °C with a shaking speed of 1000 rpm. All assays were carried out in BLI buffer (10 mM HEPES pH 7.5, 150 mM NaCl, 0.1 mM EDTA, 0.01% (v/v) Tween-20, 15 mM imidazole, 1 mg/mL BSA). Octet Ni-NTA biosensors were pre-hydrated in BLI buffer for 10 min and then charged with 1 mM NiCl_2_. The sensors were subsequently loaded with 20-fold diluted lysate containing the different binders for 600 s, followed by a 300 s wash in BLI buffer.

The experiments were carried out in two stages. In the initial screening stage, all binders were tested against a single concentration of 2 µM, using an association time of 600 s and a dissociation time of 600 s (round 1 screening) or 120 s association and 120 s dissociation for round 2. Binders that produced a response larger than 0.1 nm were further characterized in a second affinity determination stage using a threefold serial dilution of the respective target proteins. In this phase, association and dissociation times were set to 30 s and 30 s for round 1 and 120 s and 120 s for round 2 of the screening, respectively. Reference sensors that were not exposed to the target were included for background subtraction. Data were collected every 0.2 s, reference-subtracted, and interstep-corrected using Octet Analysis Studio software (version 13). Sensorgrams were globally fitted to a 1:1 binding model to obtain kinetic parameters (k_on_, k_off_) and equilibrium dissociation constants (K_D_). All affinity measurements were performed in duplicate. The biosensors were regenerated by sequentially dipping them three times for 30 s each in 0.5 M EDTA, 10 mM NaOH, and 1 mM glycine (pH 1.5).

### Circular dichroism experiments

Circular dichroism (CD) measurements were conducted using an Aviv CD spectrometer (Model 215) equipped with a water-cooled Peltier unit. The protein sample (FT12) was diluted to 0.1 mg/mL in 20 mM Tris (pH 7.5) with 100 mM NaCl, and spectra were recorded at 25 °C in a 0.1 cm path-length cuvette over a range of 195-255 nm with a 1 nm step size. Three consecutive scans were averaged for each sample, and the resulting spectra were baseline-corrected using buffer measurements obtained under identical conditions.

Thermal denaturation curves were generated by monitoring CD at 222 nm while heating the sample from 20 °C to 95 °C.

### Cell lines and culture conditions

HEK-293 (human embryonic kidney) cells were cultured in Dulbecco’s modified Eagle medium (DMEM; Gibco, cat. no. 41966029) supplemented with 10% fetal bovine serum, 100 U/mL penicillin, and 100 µg/mL streptomycin at 37 °C in a humidified atmosphere containing 5% CO_2_. For transient transfection, cells were transfected with the indicated plasmids using Lipofectamine 2000 (Invitrogen, cat. no. 11668019) according to the manufacturer’s instructions.

### Binder recruitment into 5Fm condensates

HEK-293 cells were seeded onto sterile glass coverslips in six-well plates at 3 *×* 10^5^ cells per well and allowed to adhere overnight (37 °C, 5% CO_2_). The next day, cells were cotransfected with plasmids encoding emGFP-5Fm (500 ng), untagged 5Fm (1500 ng), and mCherry-binder constructs (50-500 ng). At 24 h after transfection, cells were washed twice with phosphate-buffered saline (PBS) before fixation. Cells were fixed in 4% paraformaldehyde (PFA; Sigma, cat. no. HT5011) for 15 min at room temperature. Nuclei were stained with Hoechst 33342 (Sigma) for 10 min during the final wash after fixation. Coverslips were mounted with VECTASHIELD mounting medium (Vector Laboratories, cat. no. H-1200).

### Fluorescence imaging

Images were acquired on a Nikon Eclipse Ti2 microscope controlled by NIS-Elements software, equipped with a C15440 ORCA-Fusion BT CMOS camera (Hamamatsu), a CICERO spinning-disk module (CrestOptics), and a Spectra X LED illumination system (Lumencor). A 20*×* air objective (numerical aperture [NA] 0.50) was used for live-cell assembly assays, and a 60*×* oil-immersion objective (NA 1.42) was used for all other assays.

### Image acquisition and processing of cells expressing condensates and binders

Imaging of cells was performed using a 3D stack with a Z-step of 0.5 µm. Three independent biological experiments were performed, with approximately 250 cells analyzed per condition in each experiment. Acquisition settings, including exposure time and excitation power for each channel, were kept constant across conditions and replicates.

Cells were manually segmented in napari (60) using the GFP and mCherry channels to identify cotransfected cells. After segmentation, cells were assigned to two phenotypic groups: for cells without condensates, Otsu thresholding by the scikit-image Python package (61) was applied to obtain a cell mask, and the mean fluorescence intensity outside the mask was subtracted as background. For cells with condensates, fluorescence was quantified manually in Fiji (ImageJ) (62) using regions of interest (ROIs) for extracting dilute-phase and condensate intensity.

Image analyses and plotting were performed using the seaborn (63) and Matplotlib (64) Python packages for visualization. Fiji (ImageJ) was used for manual intensity measurements. Data from all experiments were pooled and displayed as half violins, obtained from a Gaussian kernel density estimate scaled to a common width and truncated at the range of the data, with the individual measurements shown alongside as horizontally jittered points; horizontal lines indicate the subgroup medians. For cells containing condensates, the mCherry enrichment ratio was calculated as the mean condensate intensity divided by the mean dilute-phase intensity. For bar plots, the percentage of cells containing condensates was calculated for each replicate as the number of condensate-positive cells divided by the total number of cotransfected cells. Bars show the mean percentage across biological replicates, with error bars indicating standard deviation (SD).

### Live assembly and disassembly

HEK-293 cells were seeded in four-well ibidi µ-Slides (cat. no. 2490888) at 6 *×* 10^4^ cells per well and incubated at 37 °C. The following day, cells were cotransfected with plasmids encoding emGFP-5Fm (150 ng), untagged 5Fm (450 ng), and mCherry-binder constructs (20 ng). Six hours after transfection, slides were transferred to a microscope environmental chamber maintained at 37 °C and 5% CO_2_. Cells were imaged every 10 min for 16 h. The acquisition interval was then changed to 4 s to monitor condensate disassembly.

### Intracellular concentration estimation of emGFP- and mCherry-tagged proteins

To estimate the intracellular concentrations of emGFP- and mCherry-tagged proteins, fluorescence intensities were calibrated against known concentrations of purified emGFP and mCherry proteins. Three-dimensional fluorescence image stacks were acquired from aqueous droplets containing purified fluorescent proteins dispersed in oil. Droplets were selected to approximate the size of HEK-293 cells (20-30 µm).

#### Protein expression and purification

Plasmids encoding N-terminal hexahistidine-tagged proteins (pET28a-emGFP and pET28a-FKBP-mCherry) were transformed into *Escherichia coli* BL21 cells. Cultures were grown in Terrific Broth at 37 °C until the optical density at 600 nm (OD_600_) reached 0.6. Expression was induced with 1 mM isopropyl *β*-D-1-thiogalactopyranoside (IPTG), followed by incubation at 16 °C for 16 h. Cells were harvested by centrifugation.

Cell pellets were resuspended in lysis buffer containing 50 mM phosphate buffer, 150 mM NaCl (pH 7.4), 5 mg/mL DNase I, 5 mM MgCl_2_, 1 mM phenylmethylsulfonyl fluoride (PMSF), and protease inhibitor cocktail (Sigma-Aldrich), and lysed by sonication. Lysates were incubated on ice for 2 h to facilitate DNA digestion, then clarified by centrifugation. The supernatant was incubated overnight at 4 °C with Ni-NTA agarose beads (Thermo Fisher Scientific) under gentle rotation.

Protein-bound Ni-NTA beads were washed twice with 20 column volumes of W1 buffer (50 mM phosphate buffer, 300 mM NaCl, 30 mM imidazole, pH 7.4), followed by two washes with 20 column volumes of W2 buffer (50 mM phosphate buffer, 150 mM NaCl, 10 mM imidazole, pH 7.4). Proteins were eluted with buffer containing 150 mM phosphate buffer and 300 mM imidazole (pH 7.4). Eluted fractions were buffer-exchanged into 50 mM phosphate buffer and 150 mM NaCl (pH 7.4) using PD-10 desalting columns (Cytiva/Amersham Biosciences) according to the manufacturer’s instructions.

Protein concentrations were measured using a bicinchoninic acid (BCA) assay kit (Sigma-Aldrich) according to the manufacturer’s instructions. Absorbance at 562 nm was measured using a cuvette spectrophotometer, with each sample measured in triplicate. Protein purity was assessed by 12% SDS-PAGE.

Water-in-oil emulsions were prepared using PHS-PEO-PHS block copolymer (Arlacel P135) dissolved in mineral oil (0.4 mg/mL). A 1 µL aliquot of the fluorescent protein solution was mixed with 100 µL of the block copolymer/oil mixture, and micrometer-sized water-in-oil droplets were generated by vortexing for 20 seconds. Serial dilutions of each purified protein stock were prepared to generate a range of known protein concentrations. The emulsion was placed on a coverslip for imaging. Mean fluorescence intensity was measured from the images and plotted against protein concentration to generate a calibration curve.

### Single-molecule fluorescence *in situ* hybridization

Single RNA molecules were detected using the previously described single-molecule inexpensive FISH (smiFISH) method (65). To detect MS2-tagged RNA, 24 transcript-specific primary probes were prehybridized with a Cy3-labeled secondary FLAP probe as previously described (66). HEK-293 cells were seeded onto sterile glass coverslips in six-well plates at 3 *×* 10^5^ cells per well and allowed to adhere overnight (37 °C, 5% CO_2_). The next day, cells were cotransfected with plasmids encoding 5Fm-EBFP2 (500 ng), untagged 5Fm (1500 ng), iRFP-4xMS2 (250 ng) and tdMCP-emGFP-binder constructs or their respective controls devoid of tdMCP (250 ng).

At 24 h after transfection, cells were fixed in 4% PFA in PBS for 20 min at room temperature and permeabilized overnight in 70% ethanol at 4 °C. Cells were washed once with PBS and incubated for 15 min at room temperature in freshly prepared 15% formamide in saline-sodium citrate (SSC) buffer. Hybridization buffer contained 15% formamide (Fisher), 1*×* SSC, 0.34 mg/mL tRNA (Merck), 2 mM vanadyl ribonucleoside complexes (VRC; Merck), 0.2 mg/mL RNase-free bovine serum albumin (BSA; NEB), and 10% dextran sulfate (Merck). Fluorescent probe duplexes (2 µL) were added per 100 µL of hybridization buffer. Coverslips were incubated with 50 µL of hybridization mixture overnight at 37 °C in a humidified chamber. The next day, coverslips were washed twice for 40 min in 15% formamide in 1*×* SSC, rinsed twice in PBS, and mounted on glass slides with VECTASHIELD mounting medium.

### RNA quantification

Cells were manually segmented using PyImageJ, a Python interface to ImageJ (67). Binary masks generated from manually drawn ROIs were used as cell labels. Condensates were segmented in the corresponding fluorescence channel using Otsu thresholding. The resulting binary condensate masks were dilated by five pixels before quantification of condensate-associated RNA. RNA molecules were detected and counted using Big-FISH version 0.6.2 (68). Individual RNA spots and the estimated number of RNA molecules within clusters were quantified using the previously described Big-FISH pipeline (66). RNA molecules were classified as condensate-associated when their detected coordinates fell within the dilated condensate mask.

### Statistics and Reproducibility

No statistical method was used to predetermine sample size. Sample sizes were chosen to match those generally used in the field and the experience of our laboratory with comparable assays. The number of cells analyzed is given in each figure panel. All attempts at replication were successful. Statistical significance was assessed using a two-tailed Student’s t-test assuming equal variances, implemented in SciPy 1.15.2 (69) with Python 3.10.

## Acknowledgements

We thank Patrick England and Sébastien Brûlé of the Molecular Biophysics Platform at the Institut Pasteur for their help with the BLI and CD experiments. We also thank Orso Subrini and Nicolas Wolff for their help with binder expression. Funding: This work was supported by the Fondation pour la Recherche Médicale (grant number SPF202409019466) to D.D.V. and FRM PMT202607052476 to Z.G.; E.L. and A.B. acknowledge funding from the Swiss National Science Foundation (SNSF) under grant CRSII5_193740 and of the French Agence Nationale de la Recherche (ANR) under grant ANR-21-CE30-0001. The funders had no role in study design, data collection and analysis, decision to publish, or preparation of the manuscript.

## Author contributions

D.D.V., M.B., and Z.G. conceived the project. D.D.V. designed and screened all the binders with the help of M.P. and E.R. S.A. performed the cell-based experiments and data analysis. V.A. implemented smFISH experiments. E.L. and A.B. designed the ultra-coarse-grained simulations; E.L. performed the simulations and analyzed the resulting data, and A.B. supervised the modeling study. D.D.V., S.A., M.B., and Z.G. analyzed the data and wrote the original draft of the manuscript, with contributions from E.L. and A.B. All the co-authors edited and approved the final version of the manuscript.

## Data availability

All data supporting the findings, including the sequences of proteins used in this study as well as the raw data for the BLI traces, are provided with the paper in the source file. All data needed to evaluate the conclusions in the paper are present in the paper and the Supplementary Information. Previously published protein structures were retrieved from the Protein Data Bank under accession code 1EYM (Fm homodimer). The trajectories from the ultra coarse-grained simulations of 5Fm condensates are available on Zenodo at https://doi.org/10.5281/zenodo.25204757.

