## Supplementary Information for "De novo designed protein binders for programmable control of biomolecular condensates"


### Supplementary Figures

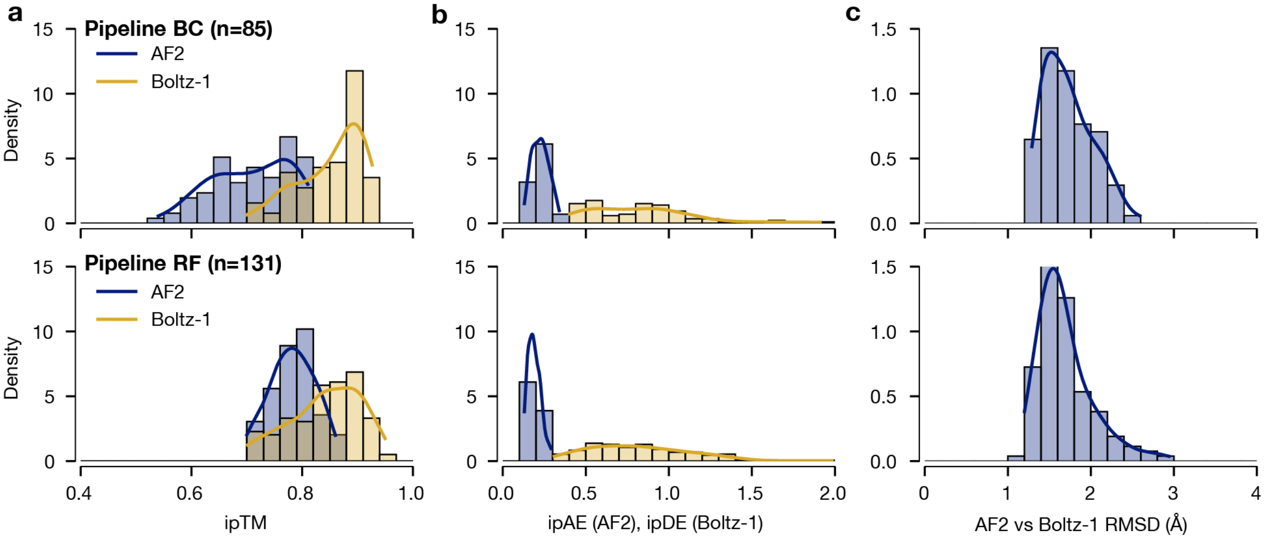


**Figure S1. Confidence metrics of first-round designs obtained from the BC and RF design pipelines.** Designs from pipeline BC (top row, n = 85 designs) and pipeline RF (bottom row, n = 131 designs) were predicted in complex with Fm by AlphaFold 2 (AF2, blue) and Boltz-1 (yellow). Histograms show the distributions and solid lines the corresponding kernel density estimates of (**a**) interface predicted TM-score (ipTM) and (**b**) interface predicted aligned error (ipAE, AF2), interface predicted distance error (ipDE, Boltz-1), in Å and (**c**) backbone $C\alpha$ RMSD (Å) between the AF2 and Boltz-1 models of the same design after superposition on Fm.

**a**

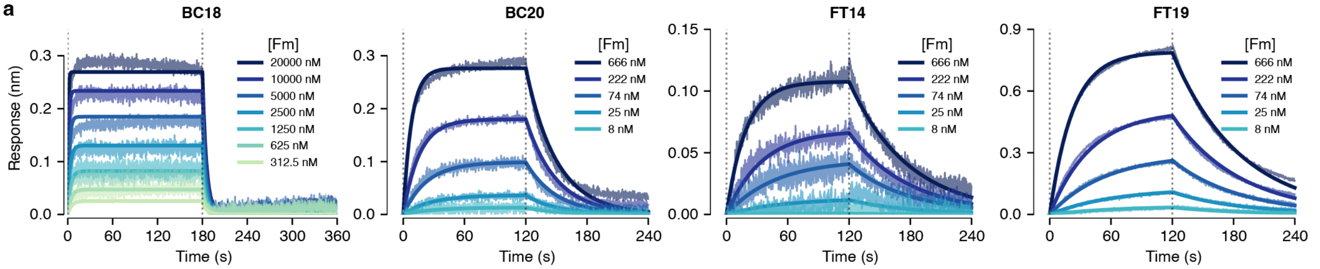


**b**

| Binder | $K_D$ (nM) | $k_{on}$ ($M^{-1}s^{-1}$) | $k_{dis}$ ($s^{-1}$) |
| --- | --- | --- | --- |
| FT12 | 47.5 ± 0.2 | 1.03e+05 ± 3.26e+02 | 4.92e-03 ± 8.88e-06 |
| A28M | 137.0 ± 2.0 | 9.54e+04 ± 1.28e+03 | 1.31e-02 ± 6.46e-05 |
| BC20 | 245.7 ± 3.5 | 1.36e+05 ± 1.85e+03 | 3.33e-02 ± 1.41e-04 |
| FT14 | 316.7 ± 6.7 | 5.39e+04 ± 1.08e+03 | 1.71e-02 ± 1.02e-04 |
| FT19 | 335.1 ± 1.8 | 4.48e+04 ± 2.36e+02 | 1.50e-02 ± 2.35e-05 |
| FT11 | 431.3 ± 2.5 | 2.36e+04 ± 1.32e+02 | 1.02e-02 ± 1.55e-05 |
| BC18 | 3595.0 ± 65.3 | 5.30e+04 ± 7.07e+02 | 1.90e-01 ± 2.34e-03 |

**Figure S2. BLI kinetic analysis of all the binders binding to Fm.** (**a**) BLI sensorgrams for BC18, BC20, FT14, and FT19 recorded at the indicated Fm concentrations (8-20000 nM). Raw data (shaded traces) are overlaid with global 1:1 binding fits (solid lines). Dashed vertical lines denote the association/dissociation boundary. (**b**) Summary of kinetic parameters derived from global fitting: equilibrium dissociation constant ($K_D$), association rate constant ($k_{on}$), and dissociation rate constant ($k_{off}$) for all characterized binders. Values are reported as best-fit value ± standard error. Experiments were performed in duplicate.

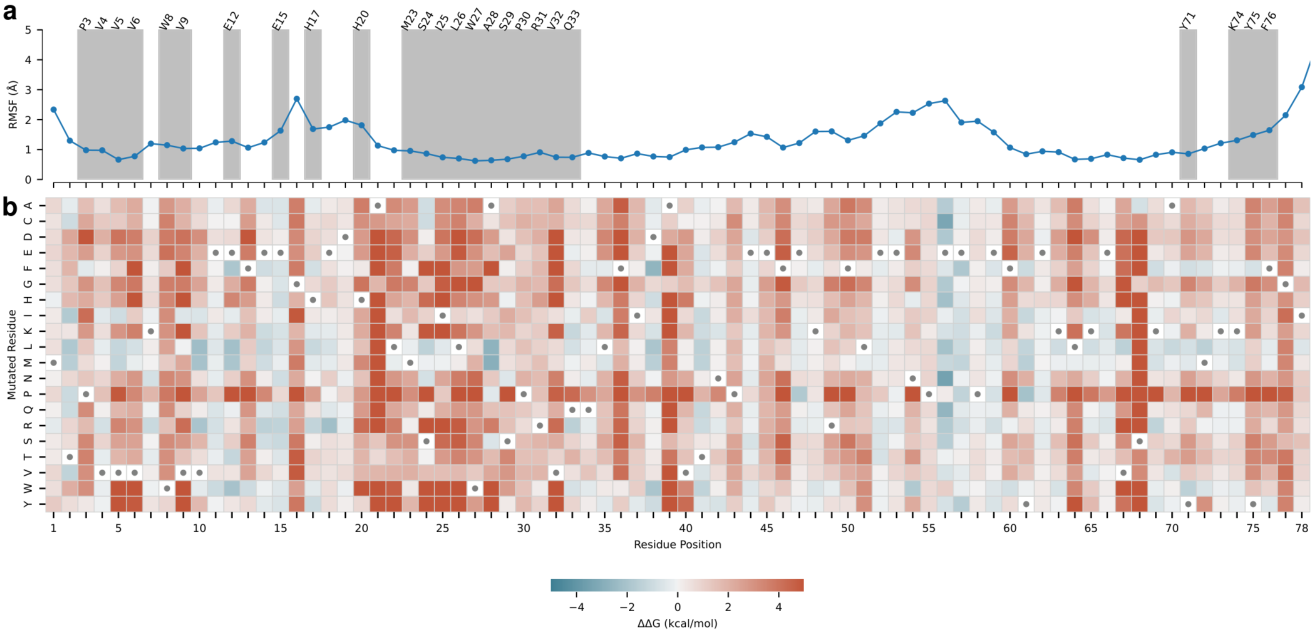


**Figure S3. Molecular dynamics simulation and FoldX *in silico* mutagenesis of the BC18-Fm complex.** (**a**) Per-residue RMSF of BC18 in the BC18-Fm complex over a 2 µs production simulation. Interface residues are highlighted with gray boxes. (**b**) Heatmap of FoldX saturation mutagenesis across all BC18 positions with calculated $\Delta\Delta G$ values (kcal/mol). Gray dots indicate the native amino acid at each position.

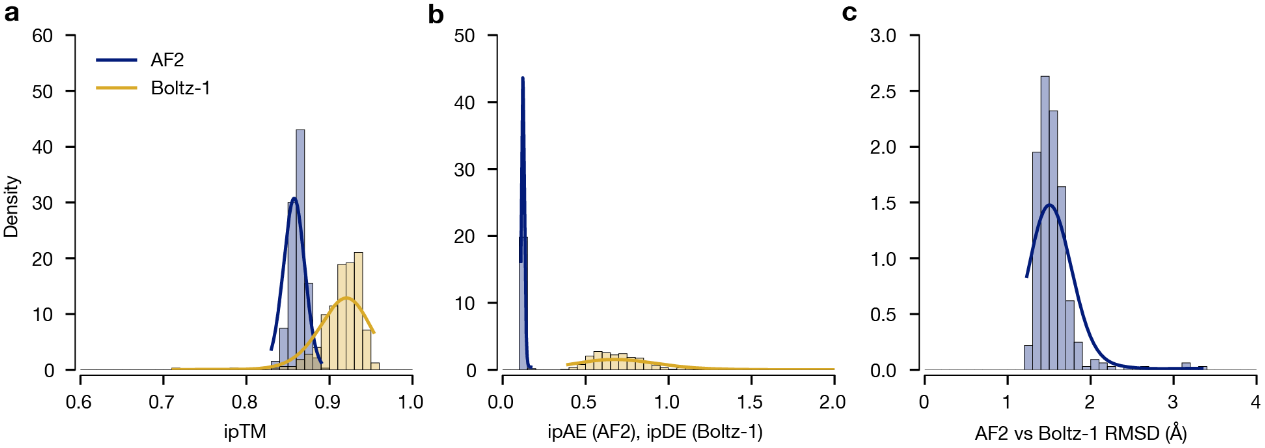


**Figure S4. Confidence metrics of BC18 sequence redesigns predicted in complex with Fm.** A total of 323 redesigned BC18 sequences were predicted in complex with Fm by AlphaFold 2 (AF2, blue) and Boltz-1 (yellow). Histograms show the distributions and solid lines the corresponding kernel density estimates of (**a**) the interface predicted TM-score (ipTM), (**b**) the interface predicted aligned error (ipAE, AF2) and interface predicted distance error (ipDE, Boltz-1), in Å, and (**c**) the backbone C$\alpha$ RMSD (Å) between the AF2 and Boltz-1 models of the same design after superposition on Fm.

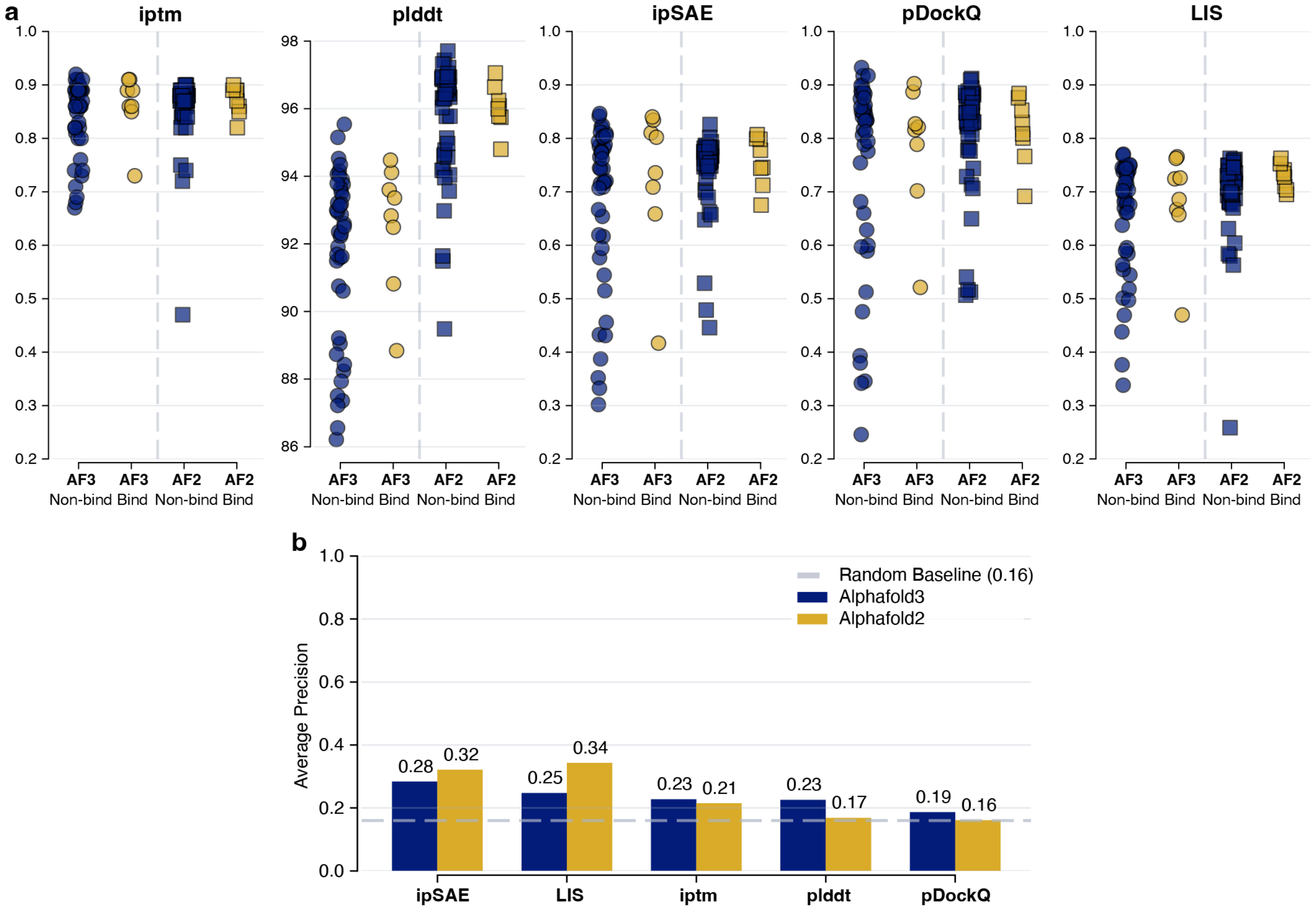


**Figure S5. Retrospective binding prediction using AlphaFold 2 and AlphaFold 3 confidence metrics for Fm binders.** (**a**) Distribution of five structure-based confidence scores (ipTM, pLDDT, ipSAE, pDockQ, LIS) for binding (yellow) and non-binding (blue) complexes predicted by AlphaFold 3 (circle) and AlphaFold 2 (square). (**b**) Average precision of each metric for discriminating binders from non-binders with AlphaFold 3 (blue) and AlphaFold 2 (yellow). The dashed gray line indicates the random baseline (0.16).

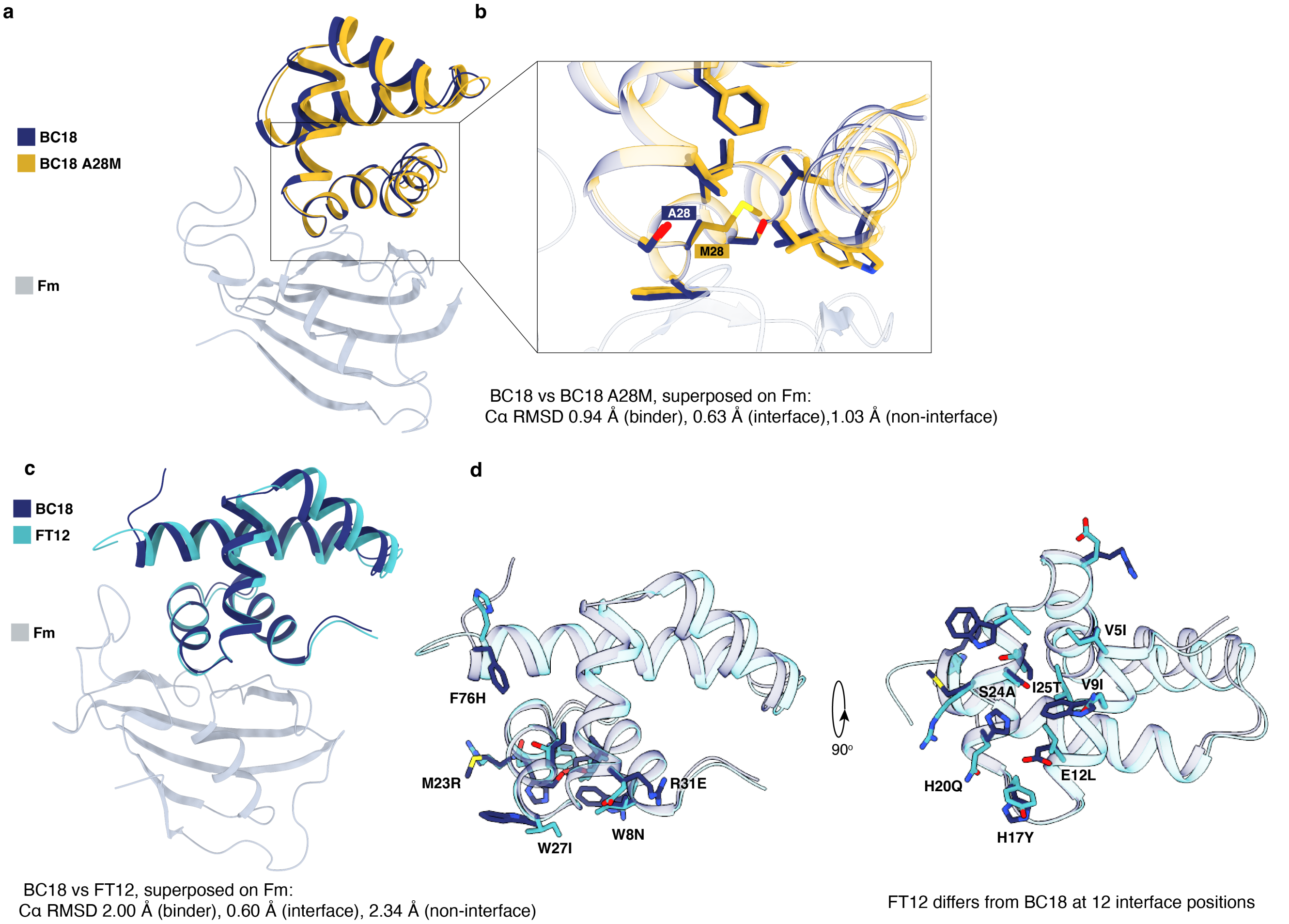



**Figure S6. Comparison of AF3 models of BC18 and the affinity-matured binders (BC18 A28M and FT12) in complex with Fm.** (**a**) BC18 (blue) and the FoldX point mutant BC18 A28M (yellow) in complex with Fm (gray). (**b**) Close-up of the boxed region in (**a**), showing position 28 and the neighboring residues. (**c**) BC18 (blue) and the proteinMPNN redesign FT12 (cyan) in complex with Fm (gray). (**d**) The 12 interface positions at which FT12 differs from BC18, shown as sticks in both models and labeled with the BC18 residue, its position and the FT12 residue. The two views are related by a $90^\circ$ rotation. FT12 shares only 61% sequence identity with BC18. All models were superposed on Fm, and the $C_\alpha$ RMSD is reported. Interface residues were defined as those with at least one heavy atom within 5 Å of the Fm protein.

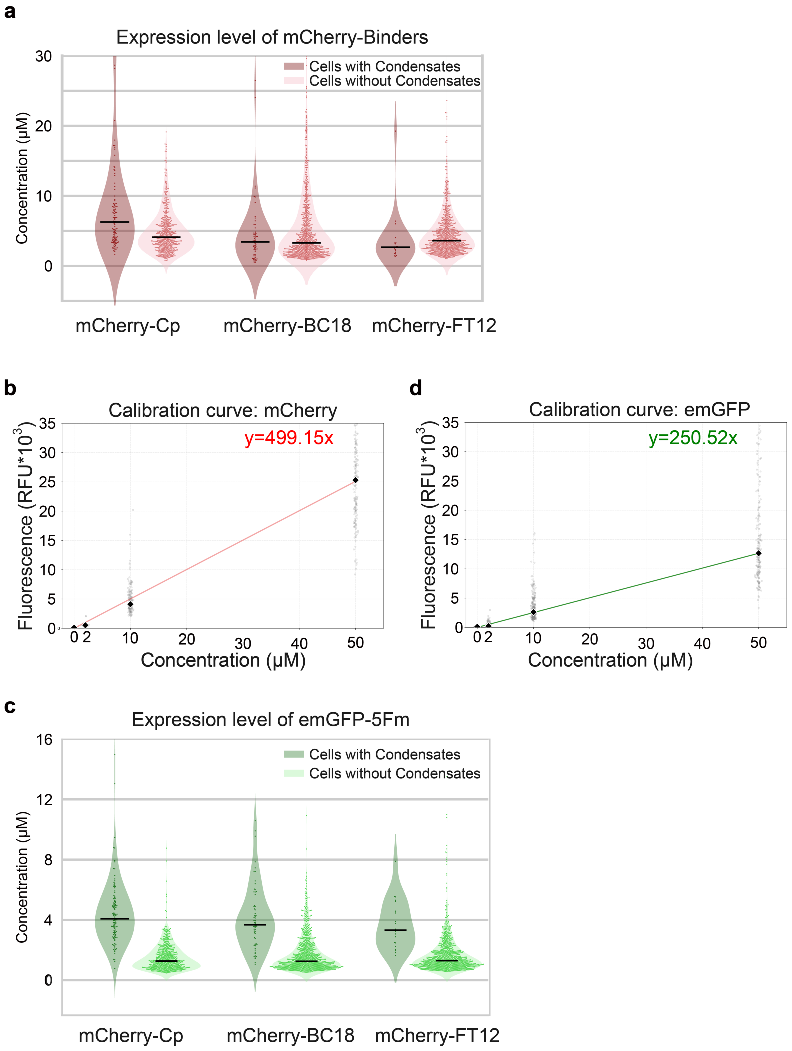


**Figure S7. Fluorescence calibration, expression matching, and estimation of the 5Fm saturation concentration in cells.** (**a**) Total cytoplasmic mCherry fluorescence distributions for mCherry-Cp, mCherry-BC18, and mCherry-FT12 in cells co-expressing emGFP-5Fm. (**b**) Conversion of mCherry fluorescence intensity into intracellular concentration using an *in vitro* calibration curve acquired under matched imaging conditions. (**c**) Estimation of the apparent intracellular saturation concentration, $C_{sat}$, for emGFP-5Fm phase separation by comparing diffuse cytoplasmic emGFP-5Fm concentrations in cells with and without visible condensates. (**d**) Expression-matched comparison of Cp, BC18, and FT12 used for condensate recruitment and inhibition analyses.

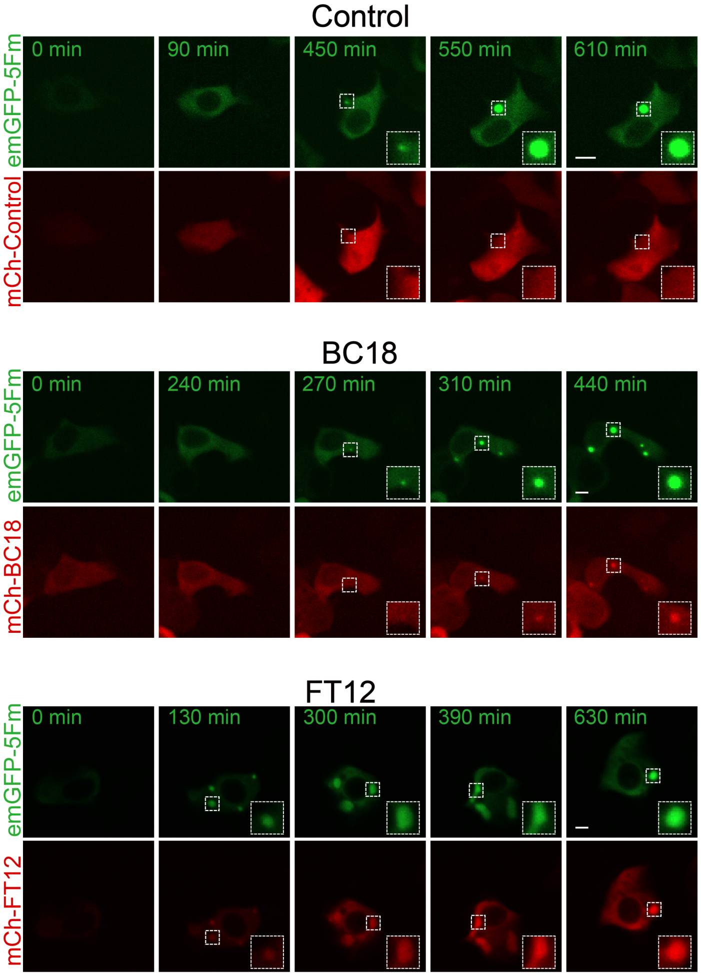


**Figure S8. Live-cell imaging of mCherry-tagged binder recruitment to emGFP-5Fm condensates over time.** Time-lapse images of HEK-293 cells co-expressing emGFP-5Fm (green) with the non-binding control protein Cp (mCh-Control), mCherry-BC18 (mCh-BC18) or mCherry-FT12 (mCh-FT12) (red), acquired from the onset of expression. For each condition the two channels are shown as separate rows and the elapsed time is indicated on each frame; dashed boxes mark the condensate shown enlarged in the inset. In all three conditions emGFP-5Fm condensates nucleate and grow as expression proceeds. BC18 and FT12 become detectable in the condensates within tens of minutes of the condensates appearing, whereas the control remains diffuse throughout. Scale bars: 5 µm (cell), 2 µm (zoom-in).

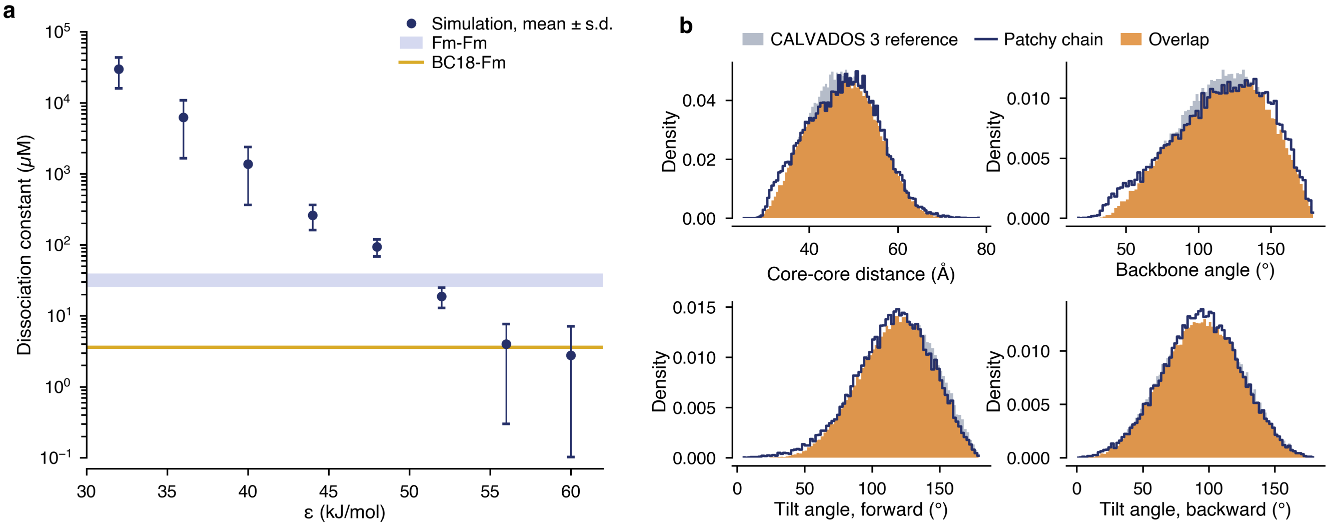



**Figure S9. Parametrization of interaction strengths and chain geometry for the ultra coarse-grained model.** (**a**) Dissociation constant ($K_D$, mean ± SD) as a function of the patch attractive interaction parameter $\varepsilon$. The shaded band and the solid line indicate the experimental target dissociation constants for Fm-Fm homodimerization and BC18-Fm binding, respectively, used to calibrate the respective interaction strengths in the coarse-grained model. (**b**) Comparison of conformational probability density distributions between the excluded-volume CALVADOS 3 reference model (gray) and the parameterized patchy-particle chain model (blue line), with the overlapping area shaded in orange. Shown are the distributions of core-core distance (top left), backbone angle (top right), forward tilt angle (bottom left), and backward tilt angle (bottom right).

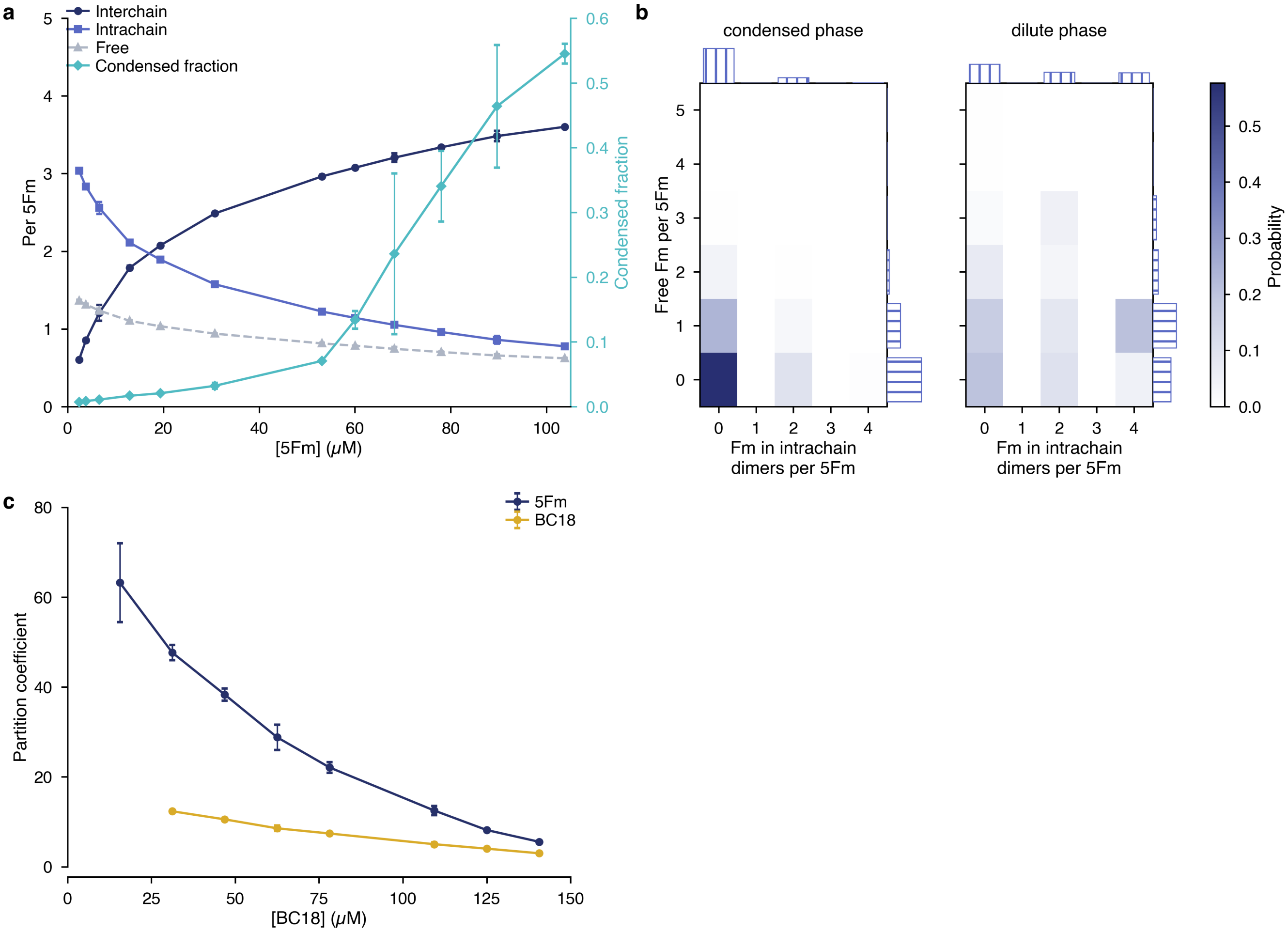


**Figure S10. Concentration-dependent association states and domain partitioning in 5Fm condensate simulations.** (**a**) Average number of Fm domains per 5Fm chain (left axis) engaged in interchain interactions (circles), intrachain interactions (squares) or free (triangles, dashed line), plotted together with the condensed chain fraction (right axis) as a function of total chain concentration (μM). (**b**) Joint distributions of free Fm domains and Fm domains engaged in intrachain dimers (with marginal histograms along the top and right axes) in the condensed phase (left) and dilute phase (right), colored by probability (color bar). (**c**) Partitioning coefficients (defined as the ratio of condensed-phase to dilute-phase concentration) for 5Fm chains and BC18 binders as a function of total binder concentration (μM).

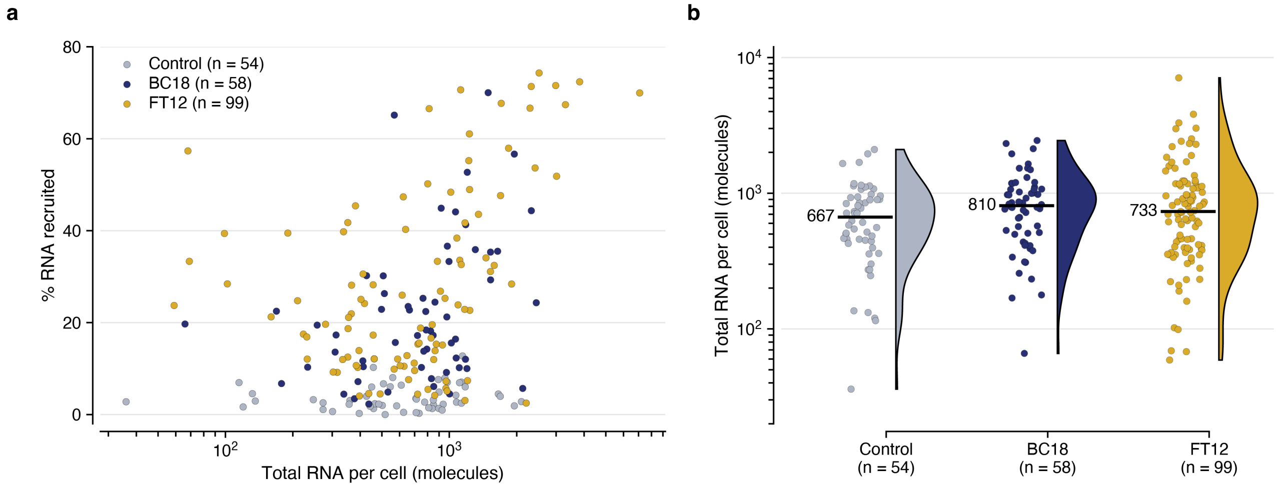


**Figure S11. RNA recruitment as a function of cellular RNA content.** The percentage plotted here is the same quantity reported in **Fig. 6c**, shown together with the total number of MS2-RNA molecules detected in the same cells. Each dot represents one cell, for the tdMCP-less control and for the tdMCP-emGFP-BC18 and tdMCP-emGFP-FT12 fusions. (**a**) Percentage of MS2-RNA associated with 5Fm condensates as a function of the total number of RNA molecules per cell. (**b**) Total number of RNA molecules per cell for each condition. The half-violin shows the distribution and the solid line indicates the median, which is comparable across the three conditions.
